# Local geometric distortions arise from nonlinear mapping of single particles into cryoEM latent spaces, affecting energy calculations

**DOI:** 10.64898/2026.12.15.774114

**Authors:** C.O.S. Sorzano, D. Herreros, A. Contreras, J. Vargas, J.M. Carazo

## Abstract

Single-particle cryo-electron microscopy (cryo-EM) increasingly uses continuous latent representations to describe structural heterogeneity and infer free-energy landscapes from particle densities. However, probability density depends on the local volume element of the chosen representation and is therefore not invariant under changes of coordinates or geometry.

We formulate continuous cryo-EM analysis as two successive mappings, from molecular conformation to image space and from image space to a latent representation. The first mapping necessarily alters local distances and densities through geometric expansion and compression, while the second one does if non-linear mappings are involved. We distinguish these reversible geometric effects from genuine information loss caused by non-injective or rank-deficient mappings. For locally regular, information-preserving transformations, we derive corrections based either on the induced Riemannian volume element or on ratios to a reference distribution propagated through the same mapping. The same framework shows that Euclidean distances and trajectories in latent coordinates are generally representation-dependent.

Our analysis is primarily diagnostic and theoretical: we identify conditions under which latent densities, apparent free energies, distances, and trajectories can be assigned a physically meaningful interpretation, and situations in which such an interpretation is not justified. We do not implement these corrections in existing heterogeneity-analysis packages, since their practical realization must be adapted to the mappings and assumptions of each method.

**Significance statement:** Cryo-electron microscopy is increasingly being used to determine molecular structures and to characterize their flexibility and estimate the energy landscapes that govern their conformational changes. Current approaches typically infer these energies from the distribution of particles in low-dimensional representations learned by computational algorithms. We show that this interpretation overlooks a fundamental problem: the local geometric distortions introduced by image formation and dimensionality reduction can create artificial energy minima and barriers, even when molecular structures are accurately reconstructed. We establish a mathematical framework to identify and correct these distortions under appropriate conditions. Our findings have broad implications for extracting physically meaningful information from learned representations, particularly as artificial intelligence becomes increasingly central to the quantitative understanding of molecular systems.

## 1 Introduction

Resolving continuous conformational heterogeneity is one of the major advances in single-particle cryo-electron microscopy (cryo-EM) (Kimanius and Schwab, 2024). Rather than reconstructing a small number of discrete structures, modern methods increasingly describe molecular variability through low-dimensional continuous representations, using approaches ranging from linear and polynomial models to variational autoencoders and other deep generative architectures (Herreros et al., 2021; Zhong et al., 2021; Tang et al., 2023; Levy et al., 2024; Li et al., 2024; Schwab et al., 2024; Shi et al., 2024; Chen, 2025; Dingeldein et al., 2025; Herreros et al., 2025a; Chen et al., 2026; Gilles and Singer, 2025).

A particularly attractive use of such representations is the inference of molecular populations and free-energy landscapes from particle densities (Dashti et al., 2014; Haselbach et al., 2018). In its simplest form, this interpretation applies Boltzmann inversion directly to the density in latent coordinates,

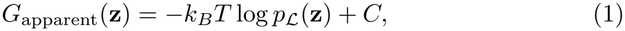

where **z** ∈ *L, p*_*L*_ is the particle density with respect to latent-coordinate volume, *k*_*B*_ is the Boltzmann constant, *T* the absolute temperature, and *C* an arbitrary additive constant. We call this quantity *G*_apparent_ because the density of a representation need not coincide with the density defined relative to the configurational measure required for a physical free energy.

More generally, probability density is defined only with respect to a reference measure. In equilibrium statistical mechanics, the canonical measure originates from the Liouville measure in phase space; after momenta and unresolved variables are integrated out, a measure is induced on the chosen configurational coordinates. Nonlinear coordinates may carry non-trivial volume factors. Obviously, linear transformations such as the ones involved in Principal Component Analysis (PCA) are not affected by these volume changes (Gilles and Singer, 2025). Thus, Boltzmann inversion relates free energy to a density relative to a specified configurational measure, not to an arbitrary coordinate density. This issue is well known in the theory of collective variables. Hartmann et al. (2011), for example, distinguish a probabilistic free energy based on the marginal density of a collective variable from a geometric free energy associated with the intrinsic measure of its level sets. We discuss this connection further in the Supplementary Material.

The problem already appears when the same molecular conformation is expressed in different representations. Distances defined from Cartesian atomic coordinates, three-dimensional Coulomb potentials, or projection images need not be equivalent and therefore induce different local volume elements. Indeed, Seitz et al. (2023) showed that the geometry of a conformational continuum changes when represented by atomic coordinates, three-dimensional density maps, or two-dimensional projections, with an additional dependence on viewing direction. Cryo-EM analysis therefore naturally involves the sequence

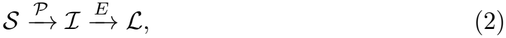

where *S* is conformational space, *P* the image-formation process, ℐ image space, *E* the encoder or dimensionality-reduction map, and *L* the latent representation.

The central point is that a regular mapping transports probability mass but can change the local volume used to express that mass. Expansion lowers the numerical density, whereas compression increases it. If the mapping is non-injective or rank-deficient, a different problem arises: distinct source states may become indistinguishable and information is genuinely lost. These two situations—geometric distortion and information loss—must therefore be distinguished.

Fig. 1 summarizes the successive transformations. Geometry may change when a molecular structure is represented as a three-dimensional potential, when that potential is projected into an image, and when the image manifold is represented in latent coordinates. For a fixed viewing direction, the same conformational displacement can produce very different image-space displacements depending on both the molecular state and the viewing direction. This geometric effect is distinct from preferred orientation or other non-uniformities in the statistical sampling of nuisance variables.

**Figure 1:**
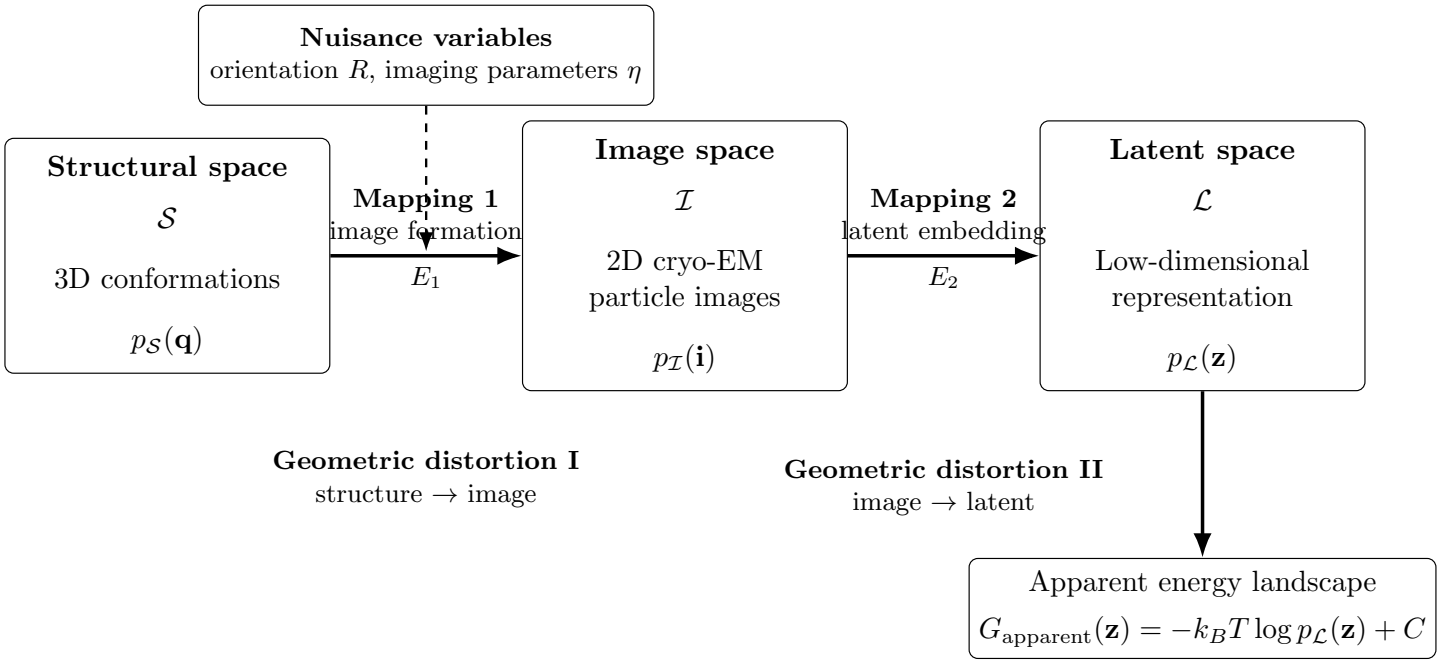
The two geometric mappings separating a physical molecular ensemble from its latent representation. A distribution of three-dimensional molecular states in structural space *S* is first transformed by the cryo-EM image-formation operator *P* into a distribution of two-dimensional images in ℐ. These images are subsequently mapped by an encoder or dimensionality-reduction transformation *E* into a low-dimensional latent space 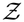.

Fig. 2 illustrates the effect in a controlled setting. A single rigid structure is observed from projection directions that uniformly sample the projection sphere. Although the orientation sampling is uniform, the corresponding projection images are not uniformly distributed with respect to Euclidean image-space geometry, and the non-uniformity becomes particularly apparent after projection onto a two-dimensional PCA representation. A similar effect was previously reported by Lederman and Toader (2023) when imaging a rotating 3D object.

**Figure 2:**
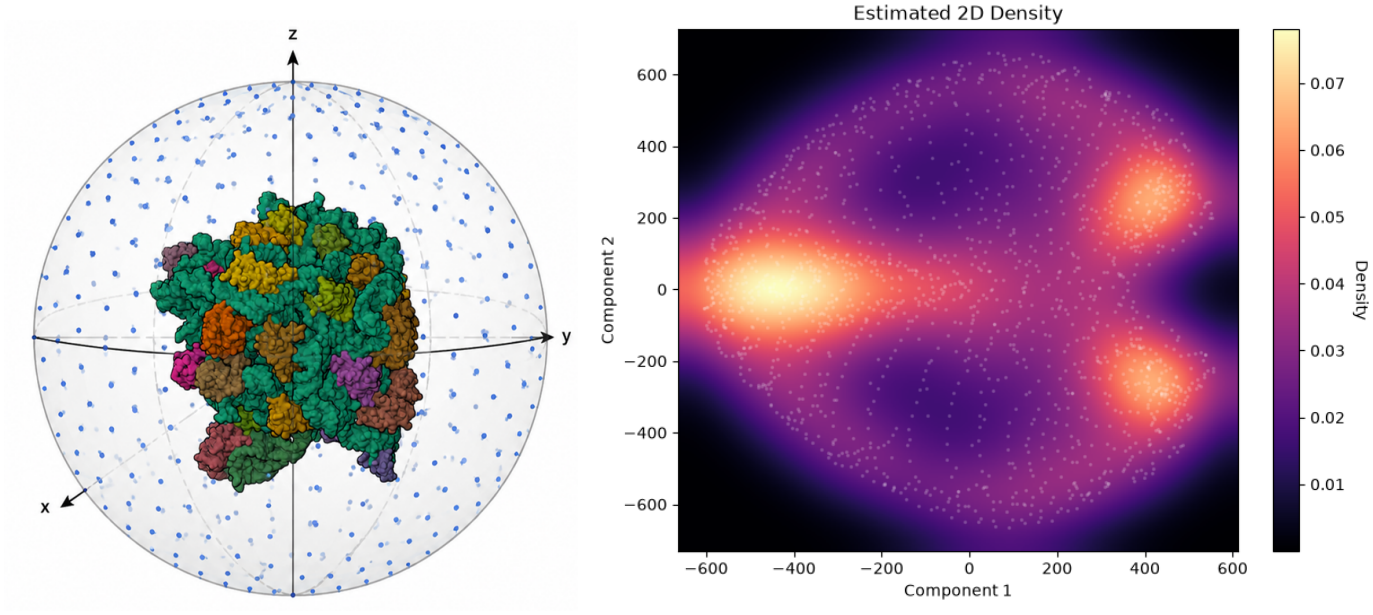
Illustration of the distortion of projection-direction density induced by the image-formation process and dimensionality reduction. Left: molecular structure surrounded by a uniform distribution of projection directions over the projection sphere. Right: estimated probability density after mapping the corresponding projection images onto a two-dimensional latent space using Principal Component Analysis (PCA).

The full analysis is presented in Sec. 5.1.

A second geometric deformation may arise when the image manifold is embedded in a low-dimensional latent space. A representation can preserve enough information for accurate reconstruction while substantially changing local distances and densities. Fig. 3 illustrates this distinction: a strongly distorted UMAP embedding can still support accurate reconstruction of the original point cloud. A closely related problem has been demonstrated for machine-learned collective variables, where different parameterizations of the same molecular ensemble can produce different apparent free-energy surfaces unless the corresponding geometric volume factor is taken into account (Dietrich and Salvalaglio, 2025).

**Figure 3:**
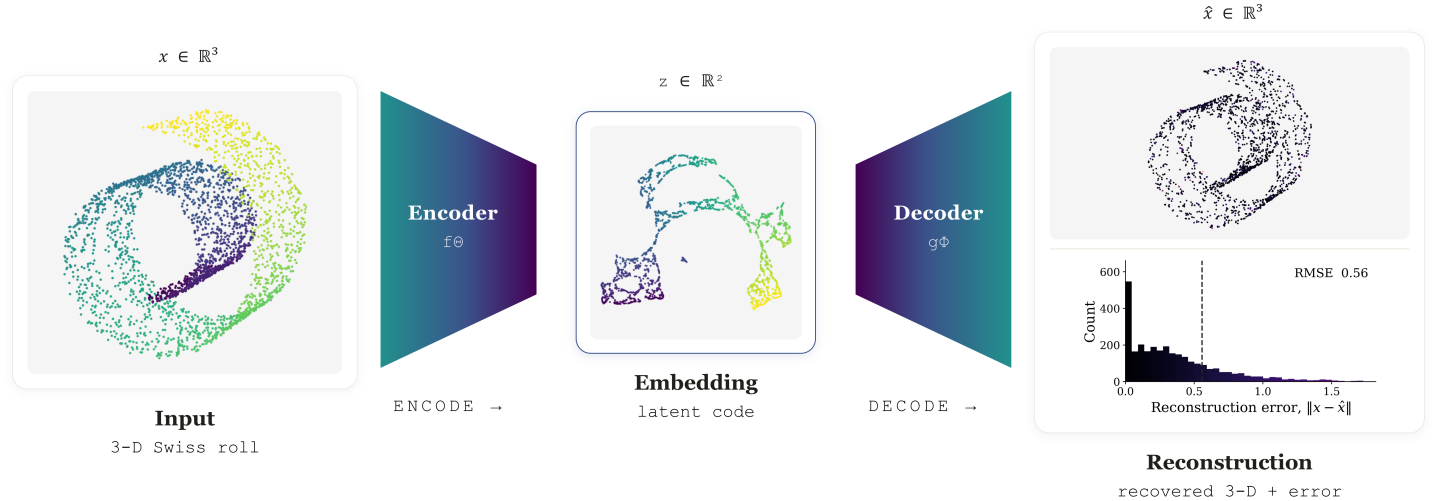
Example of geometric deformation introduced by dimensionality reduction. A Swiss-roll point cloud is embedded using UMAP (McInnes et al., 2018). The geometry of the original point cloud is substantially modified in the latent representation, while an inverse transformation trained to recover the original data can largely undo this deformation. Accurate reconstruction therefore does not imply that Euclidean distances, local densities, or trajectories measured in the intermediate latent coordinates retain their original physical meaning.

These effects have a direct thermodynamic consequence. A region compressed by the combined structure–image–latent mapping will exhibit an increased coordinate density and may therefore appear as a free-energy minimum under Eq. (1); expansion can produce the converse effect. The resulting apparent landscape may therefore contain contributions from both molecular thermodynamics and representation geometry.

This geometric ambiguity is complementary to experimental and statistical sources of uncertainty. Noise, CTF modulation, pose assignment, intensity transformations, and encoding uncertainty can also bias population estimates in cryo-EM latent spaces (Evans et al., 2026). Here we focus on the geometric effect that remains even for idealized noise-free data and known imaging parameters. Likewise, although modern methods attempt to disentangle conformation from orientation and other nuisance variables (Herreros et al., 2025a), such disentanglement does not by itself guarantee preservation of distances or volume.

The same considerations apply to trajectories and pathways. Euclidean distances, path lengths, and velocities in latent coordinates are generally representation-dependent, and an induced metric is required to recover the geometry of the corresponding source representation. Thermodynamic or kinetic pathways additionally depend on the energy landscape and dynamical model (Dashti et al., 2020; Giraldo-Barreto et al., 2021). Architectures explicitly designed to preserve metric properties may reduce this ambiguity (Yamazaki et al., 2026), but metric preservation is not guaranteed by generative priors, disentanglement, or reconstruction accuracy alone (Klindt et al., 2024; Herreros et al., 2025a).

In this work, we formulate continuous cryo-EM heterogeneity analysis as a geometric change-of-variables problem across the structure–image–representation chain. We derive the corresponding transformations of densities, distances, and volume elements; distinguish reversible geometric distortion from information loss; and describe two ways of removing geometric contributions in locally regular, information-preserving regions: an explicit correction based on the induced Riemannian volume element and a reference-measure formulation in which the common distortion cancels. Our aim is diagnostic and cautionary: to clarify when densities, apparent free energies, distances, and trajectories obtained from continuous cryo-EM representations can support a coordinate-independent physical interpretation.

## 2 Problem Formulation

The interpretation of cryo-EM latent spaces as thermodynamic energy landscapes involves two successive transformations (Eq. 2): molecular conformation is first mapped to particle images by the physical image-formation process, and the images are then mapped to a latent representation by a computational method. These transformations introduce different geometric effects. Projection expresses structural variation in a view- and imaging-dependent manner and may render distinct conformations indistinguishable, whereas the image-to-latent mapping can further stretch or compress the image manifold even when it preserves all relevant information.

The central distinction is between probability mass and probability density. A regular mapping transports probability mass, but the numerical density depends on the local volume element. For a locally one-to-one map 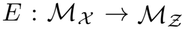,

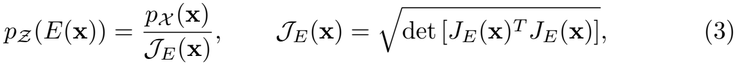

where *J*_*E*_ is the local volume-expansion factor. Hence direct Boltzmann inversion,

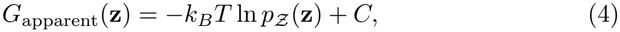

generally mixes thermodynamic populations with representation geometry: compression increases the apparent density and can mimic an energy minimum, whereas expansion can mimic a barrier. It must be noted that a PCA transformation is a simple rotation of the input data space and, consequently, its determinant *J*_*E*_(**x**) is 1.

For cryo-EM, the structure-to-image transformation is a family of mappings parameterized by nuisance variables such as orientation *R* and imaging conditions *η*,

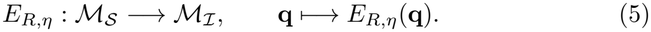

Its local geometry therefore depends on *R* and *η*, while the observed image distribution depends additionally on how these nuisance variables are sampled. Preferred orientations change the relative weighting of the view-dependent geometries, and correlations between nuisance variables and conformation introduce a further coupling. If nuisance variables are integrated out, interpreting the result as a conformational population requires either

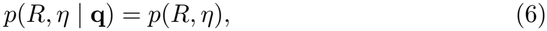

or an explicit model of their dependence on **q**.

Continuous-heterogeneity methods generally attempt to disentangle these variables, ideally mapping images of the same conformation acquired at different *R* and *η* to the same latent conformational state. Even under perfect disentanglement, however, the map from a latent conformation back to a particle image is not unique unless *R* and *η* are specified, and the latent representation may still introduce its own geometric deformation. Correcting only the image-to-latent mapping therefore recovers, at most, the geometry of the representation from which the latent variables were constructed; it does not by itself recover the thermodynamic distribution of molecular conformations.

The analysis below isolates this geometric problem by neglecting image noise and estimation uncertainty and assuming a low-dimensional, locally regular conformational manifold. These effects can further complicate population estimation but are conceptually distinct. Finally, geometric distortion must be distinguished from information loss: stretching and compression can be corrected locally when the mapping remains regular, whereas rank deficiency or many-to-one mappings eliminate structural distinctions that no Jacobian or metric correction can recover.

## 3 Recovering the Physical Energy Landscape

### 3.1 Geometric correction

In a regular, locally one-to-one region, geometric distortion of the density can be corrected from the local volume factor. If a reconstruction map 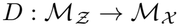 is available,

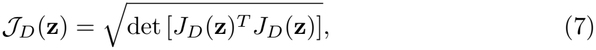

and the source-space energy can be estimated as

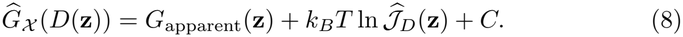

Equivalently, the correction may be written using the forward volume factor *J*_*E*_ when the forward mapping is known.

The corrected quantity depends on which transformation is being inverted. Correcting only the image-to-latent mapping,

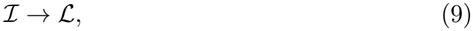

recovers the density associated with image space, not necessarily the physical conformational density. The latter additionally requires accounting for the structure-to-image transformation and its dependence on orientation and imaging conditions.

Finally, Eq. (8) removes geometric stretching or compression only where the mapping remains regular and locally invertible. It cannot recover populations of structural states that have become indistinguishable through rank deficiency or many-to-one projection.

### 3.2 A reference-distribution correction

The same geometric distortion can be removed without explicitly evaluating a Jacobian by comparing the observed distribution with a reference distribution propagated through the same mapping (Jaynes, 1963). Let *p*_*X*_ be the source density and *m*_*X*_ a reference density on the same manifold. Under a locally invertible map *E*, both acquire the same local volume factor, so that

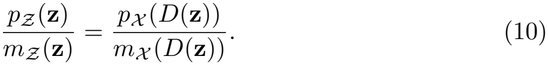

Thus, although the individual densities depend on the representation, their ratio does not.

If *m*_*X*_ is chosen uniform with respect to the intrinsic source volume over the region of interest, its transformed density 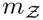 reflects only the geometric distortion of the mapping. The corrected energy is then, up to an additive constant,

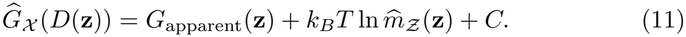

Practically, one may sample a reference population in source space, propagate it through the same transformation as the data, and estimate both densities in the target representation. The construction is not restricted to a uniform reference, and nuisance-variable effects can also cancel when they are sampled in the same way in the reference and observed populations. As before, the method removes geometric distortion but cannot recover information lost through non-injective or rank-deficient mappings.

## 4 Metric Evaluation of Distances and Trajectories

The same geometric distortion that affects probability densities also affects distances and trajectories. Euclidean distances in a transformed representation need not equal distances in the corresponding source space, and straight lines in latent coordinates need not be shortest paths on the underlying manifold.

For a locally invertible mapping with inverse *D*, the induced metric is

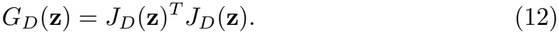

A trajectory ***γ***(*t*) in transformed coordinates has source-space length

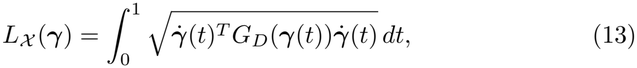

and the path minimizing this length is the corresponding geodesic. Numerical details are given in the Supplementary Material.

The interpretation of this metric depends on the mapping. A decoder *D*_2_ : ℒ → ℐ induces distances on the reconstructed image manifold, not automatically three-dimensional molecular distances. Similarly, the metric associated with the structure-to-image map measures how strongly structural displacements are expressed in a particular image and is therefore a measure of image-space observability rather than intrinsic structural magnitude.

A genuinely structural metric can be expressed in latent coordinates only if the complete map back to molecular conformation is locally invertible and sufficiently constrained. Because cryo-EM projection may be non-injective, rank-deficient, and dependent on nuisance variables, such an inverse need not exist. Thus, the induced metric provides a principled geometry for the source representation associated with a given mapping, but it cannot in general turn an arbitrary latent trajectory into a unique physical conformational pathway.

## 5 Results

### 5.1 Space distortion due to projection

To illustrate geometric distortion without the additional complexity of nonlinear neural-network optimization, we generated 1,647 noise-free two-dimensional projections of the 3D structure PDB 1JJ2 (Klein et al., 2001). Projection directions sampled the projection sphere, while the in-plane rotation *ψ* was fixed at 0^*°*^.

Only the viewing direction varies, so the underlying parameter space is two-dimensional, but its natural geometry is that of a curved manifold rather than a Euclidean plane. Moreover, the mapping from viewing direction to image,

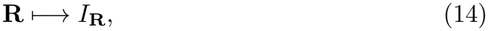

already introduces geometric distortion: equally separated directions on the projection sphere need not produce equally separated images under the Euclidean pixel-space metric. Thus, uniform sampling of orientations does not imply uniform density on the corresponding image manifold.

For visualization, the projection images were reduced to two dimensions using Principal Component Analysis (PCA). PCA introduces a second geometric deformation because the curved image manifold cannot, in general, be embedded isometrically in a two-dimensional linear subspace. Some regions are therefore compressed and others expanded. PCA was chosen precisely because its linearity makes clear that this effect does not require nonlinear optimization, regularization, or neural-network folding.

The resulting two-dimensional representation is shown in Fig. 2. Although the viewing directions were sampled uniformly, a Gaussian kernel density estimate in PCA space is strongly non-uniform. High-density regions correspond partly to local compression of the structure-to-image and image-to-PCA mappings, whereas low-density regions correspond to expansion.

This simple example therefore separates two contributions to the observed density: the geometry introduced by cryo-EM projection and the additional distortion introduced by dimensionality reduction. Consequently, variations in latent-space density cannot by themselves be interpreted as variations in physical population or free energy, even when the underlying sampling is uniform.

### 5.2 Space distortion due to embedding

To isolate the effect of a change of representation, we consider a one-dimensional analytical example in which all quantities are known exactly. Let *x* be a source coordinate distributed as a two-component Gaussian mixture, producing the density and corresponding Boltzmann-inverted energy shown in Fig. 4A–B.

**Figure 4:**
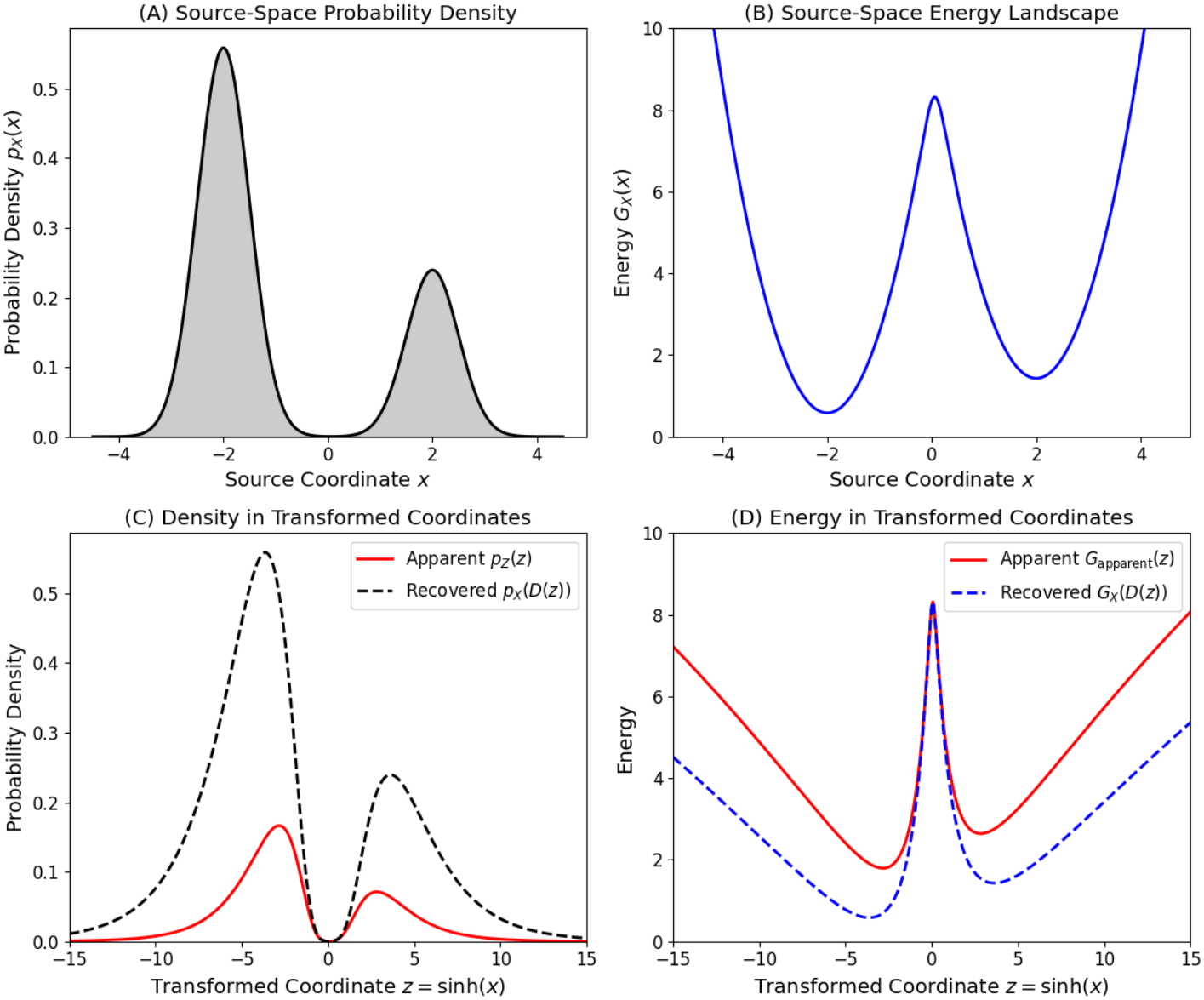
Analytical illustration of geometric distortion produced by a one-dimensional invertible mapping. (A) Source-space probability density *p*_*X*_ (*x*), modeled as a Gaussian mixture with two populated states. (B) Corresponding source-space energy landscape obtained by Boltzmann inversion. (C) Transformation through *z* = sinh(*x*). The apparent density in the transformed coordinate (red solid line) is reduced at large |*z*| because the mapping expands those regions. Correcting by the local Riemannian volume factor, or equivalently by a reference-density correction, exactly recovers the source-space density expressed in the transformed coordinate (black dashed line). (D) Corresponding energy landscapes. Direct Boltzmann inversion of the uncorrected transformed density (red solid line) underestimates the barrier between the two states, whereas the geometric correction (blue dashed line) exactly recovers the original source-space energy landscape. Because this example is smooth, one-to-one, and exactly invertible, the discrepancy is entirely geometric and involves no information loss.

We transform this coordinate using the smooth and invertible mapping

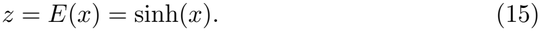

The transformation preserves all information but increasingly expands the coordinate system for large |*x*|. Consequently, probability mass is spread over a larger interval near the ends of the distribution, reducing the transformed density and altering the apparent energy (Fig. 4C–D). In particular, direct Boltzmann inversion in *z* underestimates the barrier separating the two populations.

Because the mapping is exactly invertible,

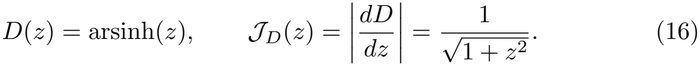

Correcting the transformed density by this volume factor recovers the original source density and energy landscape exactly. The same result is obtained with the reference-distribution correction, since data and reference populations undergo the same geometric deformation.

The transformation also distorts Euclidean distances. The source states *x* = −2 and *x* = 2 are separated by 4, whereas their transformed coordinates have Euclidean separation

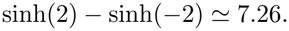

Using the induced metric instead recovers the source-space distance,

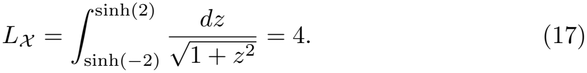

This example shows that an information-preserving and perfectly invertible representation can nevertheless substantially alter densities, apparent free energies, and Euclidean distances. In higher dimensions, the analogous distance is obtained from the geodesic of the induced metric. As emphasized above, its interpretation is always relative to the source space of the mapping; additional structure-to-image distortion or information loss must be treated separately in cryo-EM.

### 5.3 Example in a simulated dataset with CryoDRGN

To illustrate the non-uniqueness of latent-space geometry in a practical continuous-heterogeneity method, we performed a controlled experiment with CryoDRGN (Zhong et al., 2021). Two independent models were trained on exactly the same simulated dataset using the same model parameters and training conditions. The purpose was not to assess CryoDRGN reconstruction accuracy, but to test whether the latent geometry is uniquely determined by the underlying conformational ensemble.

A one-dimensional open-to-close motion of adenylate kinase was generated with HEMNMA (Harastani et al., 2020) by varying two normal-mode amplitudes along a prescribed trajectory. This conformational coordinate was sampled uniformly. The resulting structures were projected at sampled orientations and with varying CTF parameters, without additional image noise, producing 500 particle images from a known conformational population.

Figure 5 shows the latent representations obtained from two independent CryoDRGN trainings after both representations are aligned by FlexConsensus (Herreros et al., 2025b) (which is the reason why the overall shape of the landscape looks similar; the color scheme of the latent space represents the local particle density). Although both models receive the same images, they converge to noticeably different latent geometries and particle densities. This should not be interpreted as a specific failure of CryoDRGN. Rather, it illustrates a generic property of encoder–decoder models: the encoder can choose different internal parameterizations, while the decoder adapts to each choice so that the complete end-to-end reconstruction remains similar. Schematically, two solutions may satisfy

**Figure 5:**
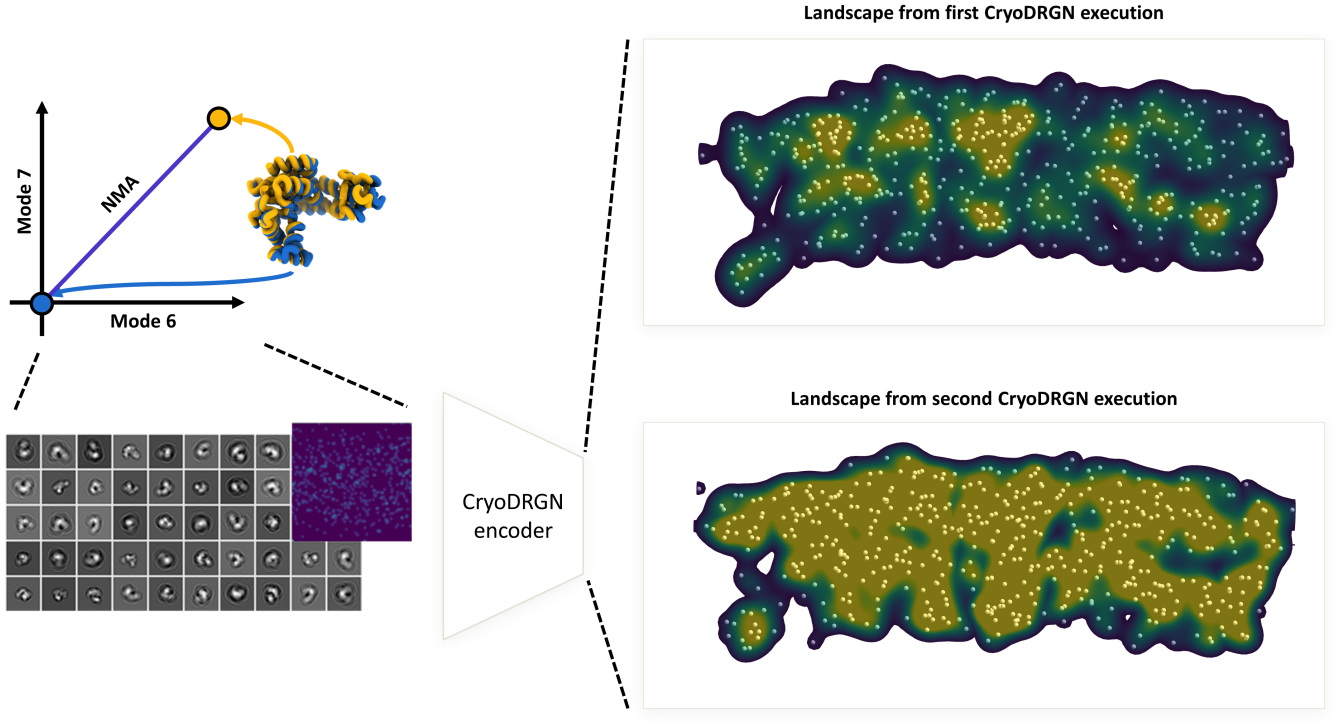
Conformational latent representations obtained from two independent CryoDRGN (Zhong et al., 2021) training runs on the same simulated adenylate kinase dataset and using the same analysis parameters. The underlying conformational trajectory and its sampling distribution are identical in both cases, whereas the geometry and local particle density of the learned latent representations differ (the color associated with the local particle density is quite distinct between the two executions). The comparison illustrates that raw latent-space density is representation-dependent and is not uniquely determined by the underlying molecular population.

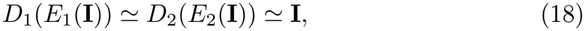

even though

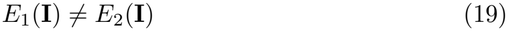

and the two latent spaces have different local distances, volumes, and densities.

The experiment therefore distinguishes reconstruction fidelity from latent geometric fidelity. Two models may encode essentially the same conformational information and produce comparable reconstructed images while assigning different coordinates to that information. The raw latent density is then not uniquely determined by the physical conformational population.

Because the simulated variability is intrinsically one-dimensional, departures from a simple one-dimensional latent trajectory may additionally reflect residual coupling between conformation and nuisance variables such as pose or CTF, as discussed previously for HetSIREN (Herreros et al., 2025a). This does not alter the main observation: different encoder–decoder factorizations can represent the same image data with different latent geometries.

We use this example only as a diagnostic demonstration. We do not compute a CryoDRGN-specific Jacobian or apply the geometric corrections developed here. Such a correction would require a method-specific implementation. The example instead establishes the more general point that similarity of the end-to-end reconstructed images does not imply uniqueness, or physical invariance, of the intermediate latent representation.

## 6 Discussion

The three examples illustrate complementary aspects of the same geometric problem. Projection will generate non-uniform image-space densities before any learned representation is introduced; a smooth invertible transformation can alter densities, apparent energies, and distances without losing information; as an example, independent CryoDRGN trainings can represent the same simulated ensemble with different latent geometries while preserving similar end-to-end reconstructions. Thus, reconstruction fidelity and representation geometry are distinct properties.

This distinction applies broadly to learned continuous representations. Regularization, disentanglement, interpretability, or expressive priors may improve latent organization without guaranteeing preservation of metric or volume (Zhong et al., 2021; Shi et al., 2024; Klindt et al., 2024; Herreros et al., 2025a). Conversely, methods explicitly designed to preserve geometry, such as cryoTWIN (Yamazaki et al., 2026), are particularly relevant, although global isometric representations may not always be possible. The induced metric can therefore serve both as a correction and as a diagnostic of geometric fidelity.

The corrections developed here address only reversible geometric distortion. They cannot recover structural distinctions lost through non-injective or rank-deficient mappings, nor do they correct experimental effects such as preferred orientations, image noise, uncertainty in pose or CTF parameters, or particle selection (Evans et al., 2026). Similarly, a metric induced by an image-to-latent decoder describes distances on the reconstructed image manifold, not automatically three-dimensional structural distances. A geodesic minimizes metric path length, but a physical transition pathway depends additionally on the free-energy landscape and dynamical model.

The formulation is closely related to change-of-variables methods such as normalizing flows and invertible neural networks (Papamakarios et al., 2021; Ardizzone et al., 2018), but cryo-EM mappings are generally defined on lower-dimensional manifolds and need not be globally invertible. The corresponding local volume change is therefore described by a Gram determinant, while the reference-distribution approach provides an alternative when explicit Jacobian evaluation is impractical.

Practical implementation remains method-dependent. Jacobian-based corrections may be computationally expensive, reference distributions must be physically and geometrically meaningful, and density estimation becomes difficult in higher dimensions. Stochastic latent-variable models introduce further broadening that must be separated from deterministic geometric distortion.

Finally, even a geometrically corrected population is not automatically an equilibrium thermodynamic ensemble. Sample preparation and selection can alter observed populations independently of representation geometry. Boltzmann inversion therefore requires both an appropriate geometric measure and the usual statistical-mechanical assumptions about the sampled ensemble.

## 7 Conclusions

Continuous cryo-EM representations should not be assumed to preserve physical densities, distances, or trajectories simply because they reconstruct the data well or form an apparently meaningful latent space. Geometric distortion, experimental sampling, and information loss are distinct effects and must be separated before assigning thermodynamic or structural meaning to latent coordinates.

We provide a theoretical framework for diagnosing and, under local regularity and invertibility, correcting the geometric component through induced volume elements or reference distributions. These corrections are not implemented here and cannot recover information already lost by the mapping. Their practical realization will therefore require method-specific choices of mapping, source-space metric, and reference measure. Quantitative free-energy landscapes, distances, barriers, or pathways should consequently be interpreted only after establishing that the geometry and information content of the representation support such conclusions.

## Acknowledgements

This work was supported by Grant PID2022-136594NB-I00 funded by MICIU/AEI/10.13039/501100011033 and by “ERDF A way of making Europe”, by the European Union, and by Grant AIA2025-164165-C43 funded by MICIU/AEI/10.13039/501100011033. Additional support was provided by the Comunidad Autónoma de Madrid through Grant S2022/BMD-7232. This work also received funding from the European Union through Horizon Europe under Grant Agreements No. 101094131 (Fragment Screen), No. 101131875 (EOSC Beyond), No. 101131588 (FHERITALE), No. 101131096 (ELIXIR STEERS), No. 101188179 (EOSC Data Commons), and No. 101225089 (XBuilder). We also acknowledge economical support from the Spanish Ministerio de Ciencia e Innovación (PID2022-137548OB-I00 funded by MCIN/AEI/10.13039/501100011033/) and by ERDF A way of making Europe.

## 1 General Problem Formulation

The problem considered in this work can be formulated generically as the transformation of a probability distribution between two representations of the same underlying system. Let *X* denote a source space and 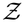 a target space, and let

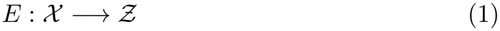

denote the forward mapping between them. The notation *E* is used here in a generic sense and does not necessarily imply a learned encoder. In the two transformations relevant to cryo-EM continuous heterogeneity, it represents two different operations:

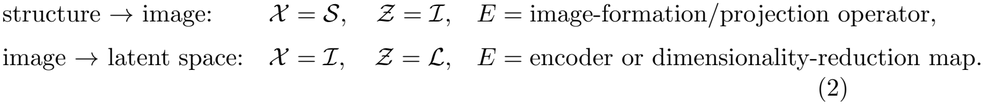

Thus, the mathematical discussion below concerns a generic transformation *E* and can subsequently be particularized to either step.

Likewise, we denote by

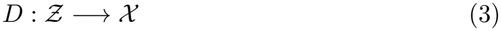

an inverse or reconstruction mapping whenever one exists. Again, *D* should be understood generically. For an encoder–decoder architecture, *D* may be the explicitly learned decoder. For the image-formation problem, there is in general no deterministic inverse that reconstructs a three-dimensional structure from a single projection image. Nevertheless, on regions where the forward mapping is locally one-to-one, a local mathematical inverse may exist, possibly after conditioning on nuisance variables such as particle pose. The specific meaning and limitations of *D* for the two cryo-EM mappings are discussed separately below.

### 1.1 Intrinsic manifolds and probability measures

Although *X* and 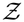 may be high-dimensional ambient spaces, the states represented by the data generally occupy lower-dimensional submanifolds. Let

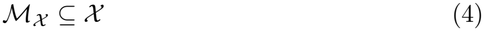

denote the source manifold and let

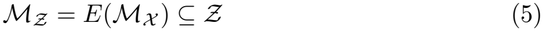

denote its image under the forward mapping. In the regular, information-preserving case considered below, both manifolds have the same intrinsic dimension,

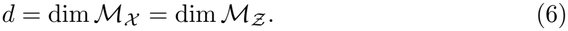

This intrinsic dimension should be distinguished from the dimensions of the ambient spaces. When Euclidean ambient coordinates are used, we may write

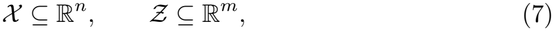

with, in general, *d* ≤ *n* and *d* ≤ *m*. The ambient dimensions *n* and *m* need not be equal.

This distinction between intrinsic and ambient dimensionality is essential. Mapping a *d*-dimensional manifold embedded in a high-dimensional space into an ambient space of lower dimension does not by itself imply information loss, provided that the target space can still contain a faithful *d*-dimensional representation. Local dimensional collapse occurs when the rank of the mapping restricted to the manifold falls below *d*. Even when the local rank is *d*, global information loss may still occur if distinct source states are mapped onto the same target state.

Let *µ*_*X*_ denote the probability measure on the source manifold *M*_*X*_. Whenever this measure admits a density *p*_*X*_ (**x**) with respect to the intrinsic source-space volume element *dV*_*X*_ (**x**), we write

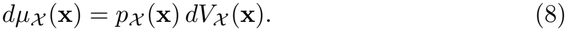

The forward mapping *E* transports this probability measure onto the target manifold, defining the pushforward measure

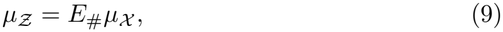

where *E*_#_ denotes the pushforward operator. Explicitly, for any measurable region 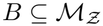,

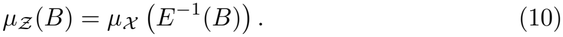

Thus, the probability assigned to a region of the target representation is equal to the probability of all source states mapped into that region. Probability mass is therefore transported by *E* without being altered.

A probability density, however, is defined relative to a particular volume element. Consequently, although the probability measure is transported consistently by *E*, its density generally changes when the mapping stretches or compresses local volumes. This distinction between probability mass and probability density is central to the geometric distortion considered below.

This point is particularly important in the two-stage cryo-EM problem. For the first transformation, *p*_*X*_ may correspond directly to the physical distribution of molecular states. For the second transformation, *p*_*X*_ is instead the probability density already present in image space and may therefore already contain distortions introduced by image formation and experimental sampling. Correcting only the second transformation can recover the image-space distribution, but not necessarily the original physical distribution of molecular structures.

### 1.2 The regular locally invertible case

We first consider a regular region of the underlying manifold in which *E* preserves the intrinsic dimension *d* and is locally one-to-one. In the ideal noise-free setting, a local inverse can then be defined such that

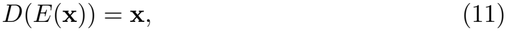

for **x** in that region of *M*_*X*_.

When the source representation itself is observed with experimental noise, as in the image-to-latent mapping, the transformation instead acts on a noisy observation,

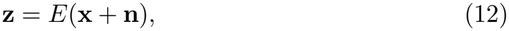

where **x** denotes the underlying clean signal and **n** the experimental noise. In this case, the reconstruction map is not expected to reproduce the particular realization of the noise, but rather the underlying clean state,

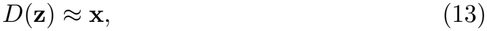

or equivalently,

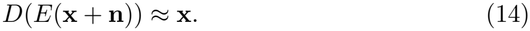

Thus, *D* should not in general be interpreted as an exact inverse on the full noisy observation space. The notion of inverse used here is geometric rather than algorithmic: *D* need not be a learned neural-network decoder, nor even be computationally available. It represents the local reconstruction map associated with *E* on the underlying clean-data manifold whenever such a map exists.

Let

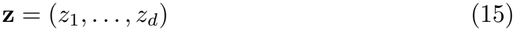

denote local coordinates on *M*_Z_. The local inverse

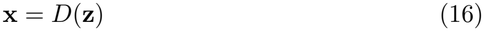

then provides a parameterization of the corresponding region of *M*_*X*_.

If the source ambient space has dimension *n*, the Jacobian

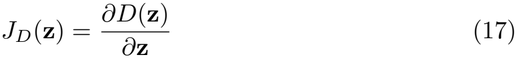

is an *n* × *d* matrix and is therefore generally rectangular. The ordinary determinant det *J*_*D*_ is consequently not defined.

Assuming the usual Euclidean metric in the ambient source space, an infinitesimal displacement *d***z** in the target coordinates produces the source-space displacement

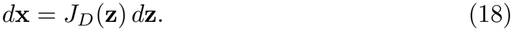

Its squared norm is

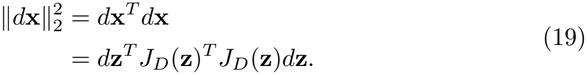

The corresponding Gram matrix,

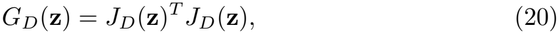

is the pullback metric induced on the target coordinates by the geometry of the source manifold.

If *D* is a smooth immersion, so that *J*_*D*_(**z**) has full column rank *d*, the intrinsic source-space volume element expressed in these coordinates is

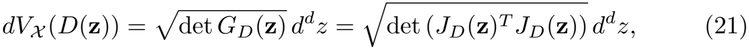

where

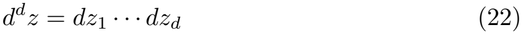

denotes the *d*-dimensional coordinate volume element on _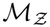_. Notice that *d***z** denotes an infinitesimal displacement vector, whereas *d*^*d*^*z* denotes a scalar *d*-dimensional volume element.

The quantity

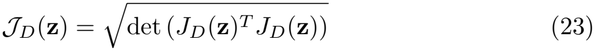

is the local volume-expansion factor associated with the inverse mapping. It measures how much an infinitesimal coordinate volume *d*^*d*^*z* expands when mapped by *D* onto the source manifold.

We now define 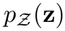 as the density of the pushforward measure 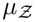 with respect to the coordinate volume *d*^*d*^*z*,

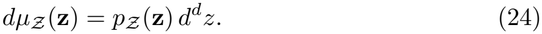

Conservation of probability under the locally invertible transformation then requires

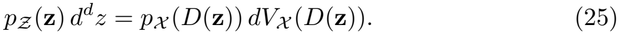

Using Eq. 21, we obtain

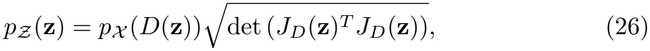

or, equivalently,

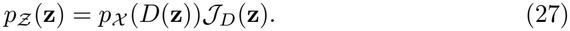

Eq. 26 expresses the fundamental geometric effect considered throughout this work. Probability mass is preserved, but its density with respect to the target coordinates changes according to the local volume deformation. Regions compressed by the forward map *E* correspond to regions expanded by its local inverse *D* and therefore acquire an increased density in the target coordinates. Conversely, regions expanded by *E* acquire a reduced target-coordinate density.

### 1.3 Equivalent formulation from the forward mapping

The same geometric effect can be described directly from the forward mapping *E*. This formulation is particularly useful when *E* is explicitly known but a local inverse *D* is unavailable or difficult to evaluate.

Let

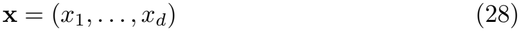

denote local coordinates on the source manifold *M*_*X*_, and consider the parameterization of the target manifold induced by the forward map,

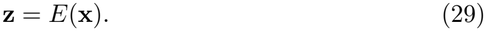

If the target ambient space has dimension *m*, the forward Jacobian

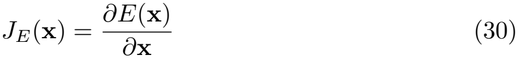

is an *m* × *d* matrix and is therefore generally rectangular. The corresponding Gram matrix is

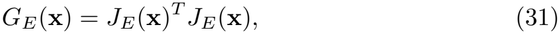

which is a *d* × *d* matrix. Assuming the usual Euclidean metric in the target ambient space, *G*_*E*_ defines the metric induced on the source coordinates by their embedding in the target space. In particular, an infinitesimal displacement *d***x** produces

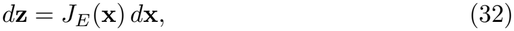

and its squared target-space norm is

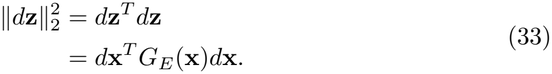

If **x** are locally orthonormal coordinates on *M*_*X*_, so that

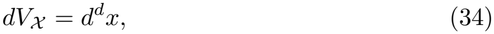

the intrinsic volume element of the transformed manifold is

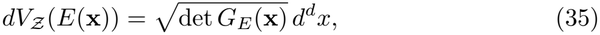

where

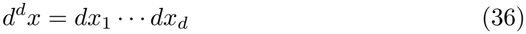

denotes the *d*-dimensional coordinate volume element on *M*_*X*_.

We define the corresponding local volume-expansion factor of the forward mapping as

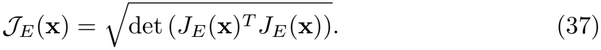

In a locally one-to-one region, conservation of probability gives

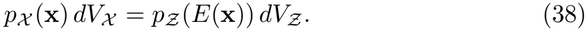

Using Eq. 35 and the assumption *dV*_*X*_ = *d*^*d*^*x*, we obtain

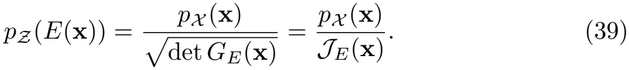

Thus, regions that are locally expanded by the forward transformation acquire a lower probability density per unit intrinsic target-space volume, whereas regions that are compressed acquire a higher density.

Eqs. 26 and 39 describe the same geometric effect from opposite directions. When *E* and *D* are true local inverses, the local volume expansion produced by one mapping is exactly compensated by the local volume contraction of the other. Which formulation is more convenient depends on the application. For a learned representation, an explicit decoder may provide direct access to *J*_*D*_. For a known physical image-formation operator, the forward Jacobian *J*_*E*_ may instead be the more natural quantity to evaluate.

### 1.4 Consequences for energy landscapes

Associated with the source probability density we may define

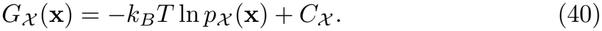

When *X* is the physical conformational space, *G*_*X*_ is the molecular free-energy landscape. When *X* is an intermediate representation, such as image space, it should instead be understood as the apparent energy associated with the density in that representation.

If the Boltzmann inversion is applied directly to the density in the target coordinates,

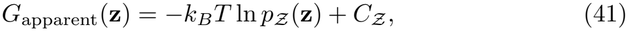

substitution of Eq. 26 yields

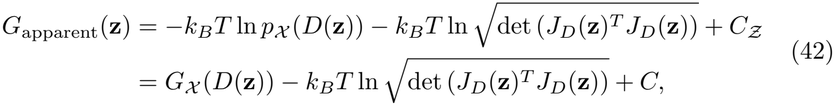

where *C* collects constants independent of the state.

Thus, the energy obtained by direct Boltzmann inversion in the transformed coordinates contains two contributions,

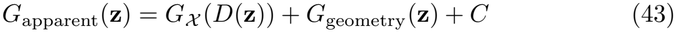

with

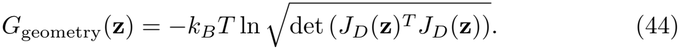

The second term is entirely geometric. It does not reflect a change in the probability mass of the underlying states, but only a change in the local volume used to represent them.

A region strongly compressed by *E* corresponds to a region strongly expanded by the inverse map *D*. The factor 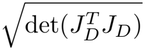 is then large, increasing the apparent density and lowering *G*_apparent_. Such a region may therefore appear as an artificially stable energy well. Conversely, expansion by the forward mapping reduces the apparent density and can generate an artificial energy barrier.

### 1.5 Composition of successive mappings

The cryo-EM problem considered in this work contains two successive transformations,

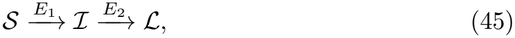

corresponding respectively to image formation and latent-space embedding. The second transformation acts on a distribution that has already been transformed by the first one. Schematically,

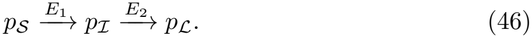

Therefore, geometric distortions accumulate through the complete chain. Whenever both transformations are locally invertible, the local volume factor of the composite transformation is the product of the corresponding local volume factors. Because free energies depend logarithmically on probability density, the associated geometric contributions are additive.

Consequently, correcting the image-to-latent mapping alone can recover the density present in image space, but it cannot remove a distortion that was already introduced during image formation. Recovering a physical thermodynamic landscape ultimately requires accounting for the geometry of the complete transformation from molecular structure to the representation in which the density is evaluated.

### 1.6 Limits of the locally invertible formulation

The previous expressions describe the regular case in which the forward map preserves intrinsic dimensionality and is locally one-to-one. This assumption must be stated explicitly because it need not hold for either of the two mappings considered in this work.

If

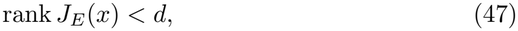

then some directions of the source manifold are locally eliminated by the transformation. Likewise, if distinct states *x*_1_≠ *x*_2_ satisfy

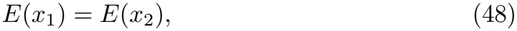

the map is globally many-to-one and no single-valued inverse *D* exists. In either situation, the transformation causes genuine information loss rather than merely a change of metric.

The pushforward probability measure remains mathematically well defined, but its density must then include the contributions of all source states that map to the same target state, or more generally an integration over the corresponding preimage. A local Jacobian correction alone cannot recover information that has been eliminated by the mapping.

This distinction will be important below. The cryo-EM projection operator can intrinsically map different three-dimensional states to indistinguishable two-dimensional observations, and its inverse also depends on variables such as particle orientation. Learned dimensionality reduction may likewise collapse distinct regions of the input manifold if the representation has insufficient dimensionality or the learned mapping is not injective. We therefore distinguish throughout this work between geometric distortion, which changes distances and volume while preserving local information, and information loss, for which no purely geometric correction can reconstruct the eliminated degrees of freedom.

## 2 First mapping: from molecular structure to image space

We now particularize the general framework introduced above to the first transformation involved in cryo-EM heterogeneity analysis: the mapping from three-dimensional molecular structure to a two-dimensional image. In the notation of the previous section, the generic forward transformation *E* is now the cryo-EM image-formation operator.

This first mapping differs conceptually from the subsequent mapping from images to a latent space. It is not a learned representation, but a physical forward operator determined by the imaging process. Moreover, although a learned embedding may possess an explicit decoder that approximately inverts the encoder on the data manifold, there is in general no deterministic pointwise inverse that reconstructs a three-dimensional molecular structure from a single two-dimensional projection. These differences affect how the geometric distortion must be analyzed.

### 2.1 The deterministic image-formation map

Let

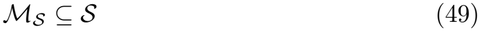

denote a *d*-dimensional manifold of molecular structures, locally parameterized by intrinsic coordinates

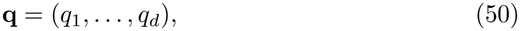

and let *ρ*_**q**_(**r**) denote the three-dimensional Coulomb potential associated with the structural state **q**, with **r** ∈ ℝ^3^.

For a known orientation *R* ∈ *SO*(3) and a fixed set of imaging parameters *η*, we define the clean image-formation map as

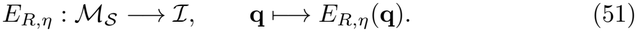

The image of *M*_*S*_ under this mapping defines the corresponding clean image manifold,

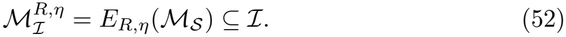

For an ideal projection without optical modulation, the image generated by the structural state **q** is

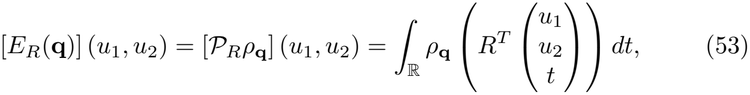

where *P*_*R*_ denotes projection along the electron-beam direction after orienting the molecule according to *R*.

Additional deterministic components of image formation, such as the CTF and in-plane transformations, can be incorporated into the same forward operator. We may therefore write more generally

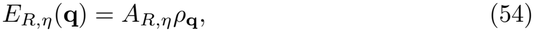

where *A*_*R,η*_ denotes the complete deterministic image-formation operator for fixed *R* and *η*.

It is useful to distinguish two different aspects of this mapping. For fixed *R* and *η*, the operator *A*_*R,η*_ is linear with respect to the three-dimensional Coulomb potential *ρ*. However, the dependence

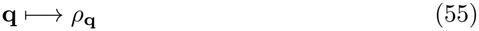

of the Coulomb potential on the molecular conformational coordinates is generally nonlinear. Consequently, the complete mapping

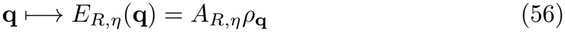

from conformational coordinates to image intensities is generally nonlinear, even though the image-formation operator is linear in *ρ*.

Experimental noise is conceptually separated from this deterministic map. After discretization of the image, let

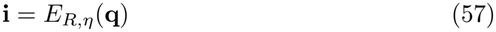

denote the clean image vector. The experimentally observed image is then

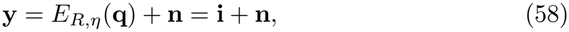

where **n** denotes a realization of the experimental noise.

The geometric analysis below concerns the clean image manifold *M*_*I*_^*R,η*^ generated by 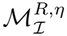. Experimental noise broadens the observed distribution around this manifold in the ambient image space, but it does not constitute a deterministic coordinate transformation and is therefore treated separately.

### 2.2 The projection Jacobian

Consider an infinitesimal displacement *d***q** ∈ *T*_**q**_*M*_*S*_ along the conformational manifold. Here *T*_**q**_ *M*_*S*_ denotes the tangent space of the conformational manifold at **q**, i.e., the vector space of infinitesimal conformational displacements accessible from that structural state. The corresponding first-order variation of the three-dimensional Coulomb potential at spatial position **r** is

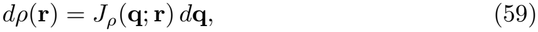

where

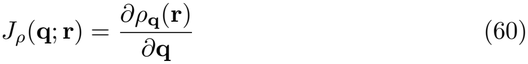

denotes the differential of the map **q** ↦ *ρ*_**q**_(**r**) at the spatial location **r**. Its *j*th column,

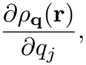

describes the first-order variation of the Coulomb potential at **r** produced by an infinitesimal displacement along the conformational coordinate *q*_*j*_.

For notational clarity, in the following we suppress the explicit dependence on **r** and write simply *dρ* = *J*_*ρ*_(**q**) *d***q** and *J*_*ρ*_(**q**) = *∂ρ*_**q**_*/∂***q**. After discretization of the three-dimensional potential over a spatial grid, *J*_*ρ*_ can be represented as an ordinary matrix.

For fixed orientation *R* and imaging parameters *η*, the corresponding first-order variation of the clean image is

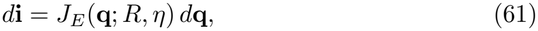

where

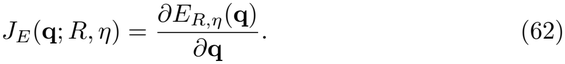

Since, from Eq. 54,

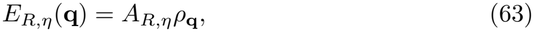

and *A*_*R,η*_ is linear in the Coulomb potential, the chain rule gives

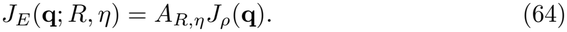

For a discretized image containing *N* pixels, *J*_*E*_(**q**; *R, η*) is an *N* × *d* matrix. Its *j*th column,

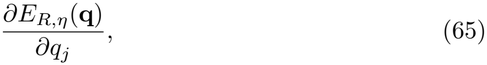

is the infinitesimal image variation generated by motion along the *j*th conformational degree of freedom.

Eq. 64 therefore provides the differential description of the first geometric transformation. For fixed *R* and *η*, its geometry is determined by two components: the dependence of the three-dimensional Coulomb potential on the conformational coordinates, encoded by *J*_*ρ*_, and the physical image-formation operator *A*_*R,η*_.

### 2.3 Metric induced by projection

Assuming the ordinary Euclidean metric in the ambient image space, the squared infinitesimal distance between two neighboring clean images is

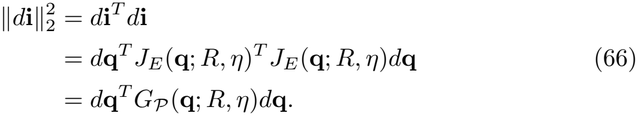

In differential-geometric notation, this scalar quantity is the squared line element 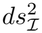 induced by the Euclidean metric of image space.

Projection therefore induces on the structural coordinates the pullback metric

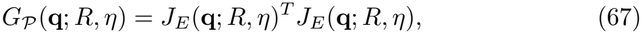

or, using Eq. 64,

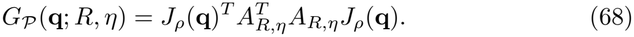

The metric *G*_*P*_ quantifies how infinitesimal conformational displacements are represented in image space. A displacement of a given magnitude in structural coordinates may produce very different image-space distances depending on both the molecular state **q** and the viewing orientation *R*. Structural changes that strongly modify the projected image produce large values of ∥*d***i**∥ _2_, whereas changes that are weakly observable from a particular viewing direction produce small values.

Thus, even before any latent-space embedding is applied, the mapping from molecular conformation to image space generally induces a non-uniform metric on the structural manifold. This constitutes the first geometric distortion in the transformation from molecular structure to the final latent representation.

### 2.4 Null space of the projection operator

An important property of projection is that a general three-dimensional density cannot be recovered from a single two-dimensional projection. On the full space of three-dimensional densities, the ideal projection operator has a nontrivial null space. In particular,

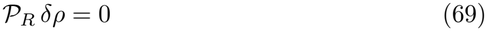

for any perturbation *δρ* whose line integrals along the viewing direction vanish. Such changes in the three-dimensional density are therefore completely invisible in the corresponding projection.

After discretization, let ***ρ*** ∈ ℝ^*M*^ denote the three-dimensional density and **i** ∈ ℝ^*N*^ the projected image. The ideal projection can then be written as

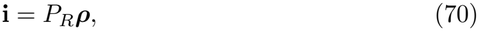

where *P*_*R*_ is an *N* × *M* matrix. Since this mapping is linear in the density, its Jacobian with respect to ***ρ*** is simply

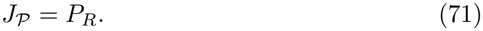

Because *P*_*R*_ has a nontrivial null space, the corresponding Gram matrix

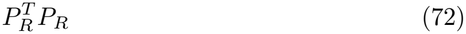

is singular. Thus, projection is intrinsically information-losing when considered on the full space of three-dimensional densities.

It is important, however, to distinguish this property from the geometry induced on the much lower-dimensional conformational manifold *M*_*S*_. In the ideal projection case, the relevant Jacobian restricted to this manifold is

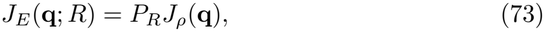

and consequently

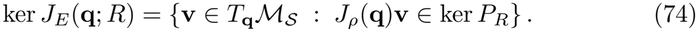

Here, the kernel (or null space) of a linear operator is the set of vectors that are mapped to zero. Thus, ker *P*_*R*_ contains all variations of the three-dimensional Coulomb potential that produce no change in the projection image for the viewing direction *R*. Likewise, ker *J*_*E*_(**q**; *R*) contains all infinitesimal conformational directions **v** whose first-order effect on the image is zero. Equation 74 therefore states that a conformational direction is locally invisible in projection whenever the corresponding variation of the three-dimensional Coulomb potential, *J*_*ρ*_(**q**)**v**, lies in the null space of the projection operator *P*_*R*_.

For the more general image-formation operator introduced in Eq. 54, the same statement becomes

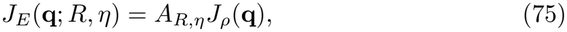

so that a conformational tangent direction **v** is locally invisible whenever

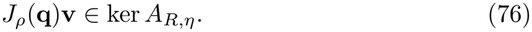

The induced metric *G*_*P*_ is therefore singular only when at least one tangent direction of the conformational manifold is locally invisible under the corresponding image-formation map. Equivalently,

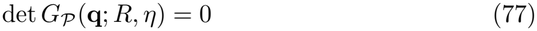

if and only if

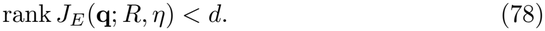

Thus, although projection is fundamentally non-injective on the full space of three-dimensional densities, its restriction to a sufficiently low-dimensional conformational manifold may retain full local rank for a given viewing direction. In such a region, all *d* infinitesimal conformational degrees of freedom remain locally distinguishable in the image, even though the complete three-dimensional density cannot be recovered from that image alone.

This distinction is physically important. A conformational perturbation whose effect on the three-dimensional density lies in the null space of the projection is invisible from that particular viewing direction, whereas the same conformational degree of freedom may become observable from another orientation. Projection therefore induces an orientation-dependent metric that may become singular for particular molecular states and viewing directions.

### 2.5 Local transformation of probability density

We first consider a regular region in which

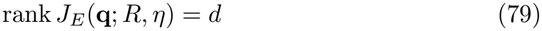

and the image-formation map restricted to the conformational manifold is locally one-to-one.

Let **q** = (*q*_1_, …, *q*_*d*_) denote local coordinates on *M*_*S*_. From the metric induced by projection, the intrinsic volume element on the corresponding clean image manifold is

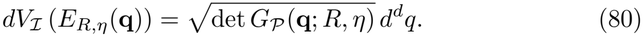

We define

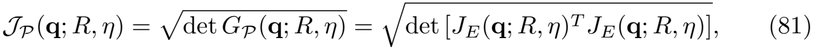

which measures the image-space volume associated with a unit coordinate volume *d*^*d*^*q* on the conformational manifold.

Assume first that the structural coordinates are locally orthonormal, so that

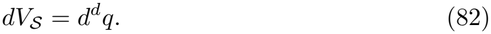

Conservation of probability under the locally one-to-one mapping requires

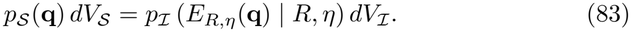

Using Eq. 80, we therefore obtain

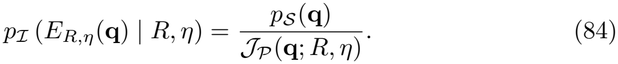

Thus, even for a perfectly known pose and in the complete absence of noise, the probability density per unit intrinsic image-space volume generally differs from the physical probability density of the molecular states. Regions in which the image-formation map locally expands the conformational manifold have a large *J*_*P*_ and therefore a reduced image-space density. Conversely, local compression produces a smaller *J*_*P*_ and an increased image-space density.

If the molecular structure is represented by the Cartesian coordinates of *N* corresponding atoms,

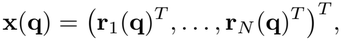

a natural structural metric is obtained directly from atomic displacements,

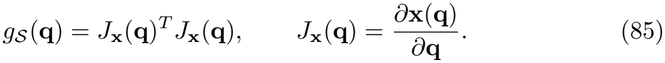

This definition depends only on the atomic positions (after removing rigid-body translation and rotation, when appropriate) and corresponds locally to a Cartesian structural-distance measure. Alternative metrics can be defined depending on the physical notion of structural similarity. For example, atomic masses may be introduced through a mass-weighted metric 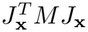. In contrast, defining the metric through the molecular Coulomb potential would additionally depend on the chosen atomic density or scattering-factor representation. These choices describe different notions of structural distance and should not be confused with the metric induced by the subsequent cryo-EM image-formation process.

Conservation of probability then gives the coordinate-independent relation

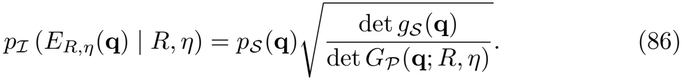

Eq. 84 is the particularization of the general density-transformation result derived in Section 1 to the cryo-EM image-formation operator. Consequently, the same conclusions concerning the geometric contribution to an apparent free-energy landscape apply directly. The distinguishing feature of the present case is that the forward operator is physically specified, so that its local distortion can be characterized directly through *J*_*E*_ and *G*_*P*_, without requiring an explicit decoder. Projection may, however, also be non-injective or rank-deficient, cases that go beyond a purely geometric change of coordinates and are considered next.

### 2.6 Non-injectivity and projection degeneracy

The previous change-of-variables expression applies only in regions where the image-formation map restricted to the conformational manifold is locally regular and one-to-one. Projection can, however, produce a more fundamental effect: distinct structural states may generate the same image.

Suppose first that *E*_*R,η*_ has full local rank *d* but is globally many-to-one. For a given image **i**, let the preimage consist of a finite set of structural states,

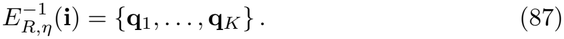

Assuming locally orthonormal structural coordinates, each inverse branch contributes according to the local change-of-variables formula derived above. The image-space density is therefore

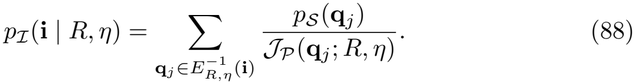

Eq. 88 separates two distinct mechanisms that modify the image-space density. The factor *J*_*P*_ accounts for local geometric expansion or compression, whereas the sum over preimages accounts for projection degeneracy: probability masses associated with distinct physical states are merged into the same observation.

A different situation arises when the forward Jacobian itself becomes rank-deficient. If

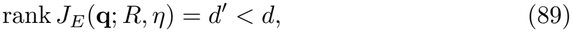

then some tangent directions of the conformational manifold are locally eliminated by the image-formation map. In this case a continuous set of source states may map onto the same lower-dimensional set of images. The determinant appearing in Eq. 84 vanishes, and the regular change-of-variables formula no longer applies.

The appropriate generalization is provided by the coarea formula (Sec. A.7). Let ^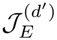^ (**q**; *R, η*) denote the *d*^′^-dimensional Jacobian of the forward mapping, equivalently the product of the *d*^′^ non-zero singular values of *J*_*E*_(**q**; *R, η*). Then, on a regular region of constant rank *d*^′^, Eq. (279) gives

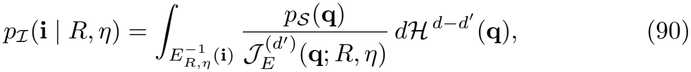

where 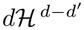 denotes the intrinsic (*d* − *d*^′^)-dimensional measure along the preimage, or fiber, 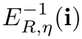.

This situation represents genuine information loss rather than a purely geometric change of coordinates. Once distinct structural states have become observationally indistinguishable, no local Jacobian correction can separate their individual probability contributions.

### 2.7 Why there is no pointwise decoder

The lack of injectivity explains why the structure-to-image mapping differs fundamentally from the encoder–decoder setting used for many latent representations. In general, there is no deterministic mapping

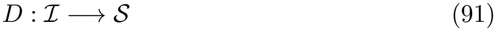

such that

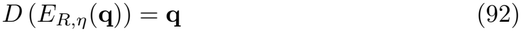

for arbitrary three-dimensional structures and projection images. A single projection does not, in general, contain sufficient information to uniquely determine the three-dimensional state from which it originated.

In a regular region of a restricted conformational manifold, and for fixed *R* and *η*, the situation may be different. If *E*_*R,η*_ is locally one-to-one and has full rank *d*, a local inverse

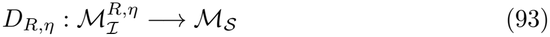

may exist such that

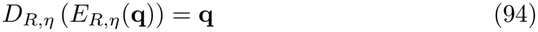

locally on the conformational manifold. This is the local mathematical inverse used in the general formulation and should not be confused with three-dimensional reconstruction in single-particle cryo-EM.

Three-dimensional reconstruction is instead an ensemble-level inverse problem. It combines many projection images acquired at different orientations, with those orientations either known or estimated during the analysis. Schematically,

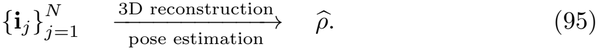

Thus, three-dimensional reconstruction does not provide a pointwise inverse of the map **q** ↦ *E*_*R,η*_(**q**) for an individual image. Rather, it uses information distributed across an ensemble of projections to estimate a three-dimensional density. It therefore does not reverse the information loss associated with any single projection image.

### 2.8 Unknown orientations, preferred orientations, and nuisance variables

In experimental cryo-EM, the orientation of an individual particle is normally not known before analysis. The clean image-formation map must therefore be considered as a function of conformation, orientation, and additional imaging parameters,

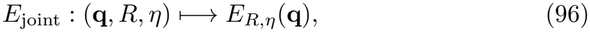

where **q** ∈ *M*_*S*_ denotes the molecular conformation, *R* ∈ *SO*(3) the particle orientation, and *η* ∈ *H* represents additional imaging parameters such as defocus, astigmatism, or in-plane transformations. The thermodynamic distribution of interest is *p*_*S*_(**q**), whereas *R* and *η* are nuisance variables associated with particle orientation and image formation.

Let the conditional distribution of orientation and imaging parameters for a given conformation be denoted by

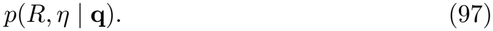

The corresponding joint probability density is

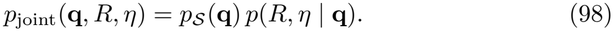

Thus, with respect to the product volume element *dV*_*S*_(**q**) *dR dη*, the joint probability measure is

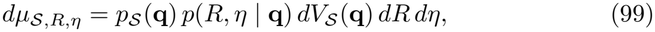

where *dR* denotes the invariant volume element on *SO*(3) and *dη* the corresponding volume element on the space of imaging parameters.

The clean image distribution is the pushforward of this joint measure through the complete image-formation map,

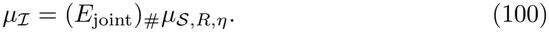

Equivalently, for any measurable region *B* ⊆ ℐ,

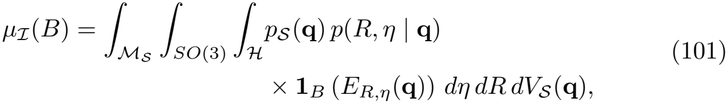

where **1**_*B*_ is the indicator function of *B*. Formally, the same pushforward may be represented using a Dirac delta as

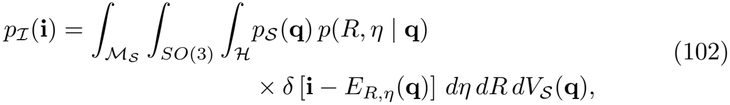

where the latter expression should be understood in the distributional sense when the clean images occupy a lower-dimensional manifold within the ambient image space.

Eq. 101 makes explicit that the clean image distribution depends not only on the thermodynamic population *p*_*S*_(**q**), but also on the sampling distribution of orientations and imaging conditions.

To connect this result with the local geometric formulation developed above, consider a regular region in which the joint map *E*_joint_ is locally one-to-one and preserves the intrinsic dimension of the joint source manifold. Let *J* _joint_(**q**, *R, η*) denote its intrinsic local volume-expansion factor, defined by

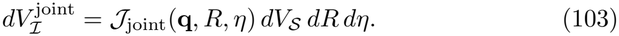

The density with respect to the intrinsic volume of the corresponding joint image manifold is then

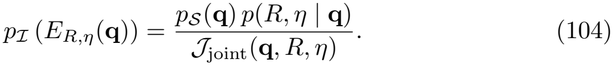

If orientation and imaging conditions are independent of conformation, then

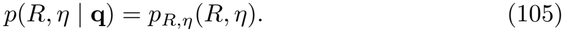

If, in addition, orientation and imaging parameters are mutually independent,

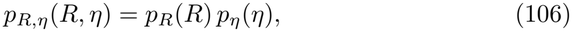

and Eq. 104 becomes

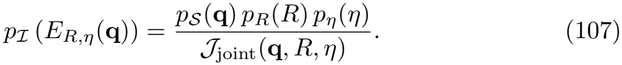

This expression makes explicit the effect of preferred orientations. A uniform orientation distribution corresponds to a constant density *p*_*R*_(*R*) with respect to the invariant measure *dR* on *SO*(3). Experimental cryo-EM datasets, however, frequently exhibit non-uniform angular sampling. Consequently, variations in image-space density may arise from the angular distribution independently of the thermodynamic population of molecular conformations.

Importantly, *J*_joint_ should not be confused with the projection factor *J*_*P*_ (**q**; *R, η*) defined previously. The latter measures the geometric distortion of conformational changes for fixed *R* and *η*, whereas *J*_joint_ describes the local geometry of the complete mapping when orientation and imaging parameters are themselves allowed to vary.

Finally, experimental noise introduces an additional stochastic transformation. If *p*_*N*_ (**n**) denotes the noise density, the probability density of the experimentally observed image **y** = **i** + **n** is

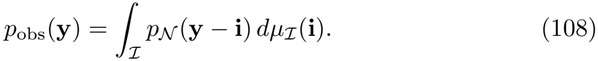

If the clean image measure *µ*_ℐ_ admits an ordinary density with respect to the ambient image-space volume element, this expression reduces to the usual convolution

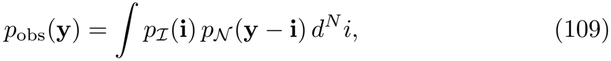

for an image represented by *N* pixels.

Experimental noise should therefore be distinguished both from the deterministic geometric distortion described by the image-formation map and from the non-uniform sampling introduced by *p*_*R*_(*R*). The observed image distribution combines thermodynamic populations, angular and experimental sampling, projection geometry, possible projection degeneracy, and stochastic noise.

## 3 Second mapping: from image space to latent space

We now particularize the general framework to the second transformation in the cryo-EM analysis chain: the mapping from the image manifold to a low-dimensional latent representation. In the notation introduced above, the source manifold is the manifold of clean cryo-EM images, *M*_ℐ_ ⊆ ℐ, and the target manifold is its representation in latent space, *M*_*L*_ ⊆ *L*.

The forward mapping is

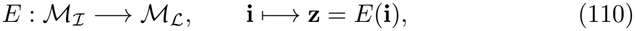

where *E* may correspond to a neural-network encoder, a linear dimensionality-reduction method such as PCA, a nonlinear manifold-learning algorithm, or any other continuous representation of the image data.

Unlike the image-formation operator considered in the previous section, this mapping is not fixed by the physics of the experiment. Its geometry depends on the particular representation chosen and, for learned methods, on factors such as the architecture, optimization procedure, loss function, regularization, and training data.

When an explicit reconstruction map is available, as in an autoencoder, it is identified with the generic inverse map

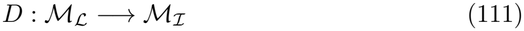

introduced in Section 1. The qualifications concerning observational noise, local invertibility, and the interpretation of *D* as an approximate inverse of the underlying clean-data manifold apply directly and are therefore not repeated here. Likewise, the metric, volume transformation, density correction, and corresponding geometric contribution to an apparent free-energy landscape are exactly those derived in the general formulation, with *X* = ℐ and 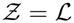.

### 3.1 Representation-dependent geometry

The distinguishing feature of this second mapping is that its geometry is a property of the chosen representation rather than of the underlying physical system. Different embeddings may represent essentially the same image manifold while assigning different coordinates, distances, and local volumes to the same set of images.

In particular, good reconstruction accuracy does not imply that the latent coordinates preserve the geometry of image space. A decoder may accurately map latent points back onto the corresponding images while the latent representation itself is locally stretched or compressed. Consequently, Euclidean distances and probability densities measured directly in latent coordinates need not have an immediate physical interpretation.

This freedom is especially relevant for learned representations. Different architectures, training objectives, regularization strategies, or even different optimization runs may produce different parameterizations of the same underlying image variability. If two such parameterizations are related by a smooth invertible transformation, they may encode the same information while exhibiting different raw probability densities in latent coordinates. The geometric correction derived in Section 1 is therefore required before interpreting such densities as free-energy landscapes.

### 3.2 Loss of information in the embedding

The preceding discussion assumes the regular case in which the embedding preserves the intrinsic dimension of the image manifold and is locally one-to-one. If

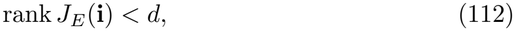

or if distinct images satisfy

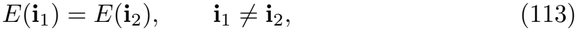

then the embedding introduces genuine information loss. In that case, no single-valued local inverse exists over the affected region, and the local metric or Jacobian correction derived for the regular case cannot recover the eliminated degrees of freedom.

As in the general formulation, it is therefore important to distinguish between geometric distortion, which changes distances and local volumes while preserving local information, and information loss, in which distinct states or directions of variability are collapsed by the embedding.

### 3.3 Stochastic encoders

Some latent-variable models, particularly variational autoencoders, are formally stochastic rather than deterministic. Instead of assigning a unique latent coordinate to an input image, the encoder defines a conditional distribution

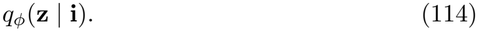

The resulting latent distribution is therefore obtained by averaging over both the image distribution and the stochastic encoder,

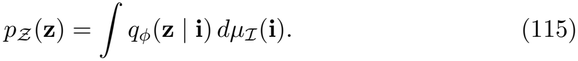

The stochastic spread introduced by *q*_*ϕ*_(**z**| **i**) should be distinguished from the deterministic geometric distortion of the underlying latent representation. When a representative latent coordinate, such as the posterior mean, is used, the deterministic framework developed in Section 1 applies to that representation, while encoder uncertainty introduces an additional contribution to the observed latent density.

## 4 Recovering the Physical Energy Landscape

### 4.1 Geometric correction in the locally invertible case

The previous sections show that a probability density measured in a transformed representation contains a geometric contribution arising from the local expansion or compression produced by the mapping. We now consider under which conditions this contribution can be removed.

Let

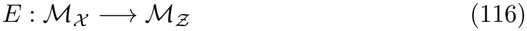

be locally one-to-one and preserve the intrinsic dimension *d*, and let *D* denote its local inverse. As derived in Section 1, the target-coordinate density satisfies

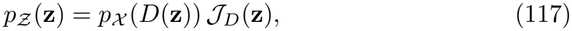

where

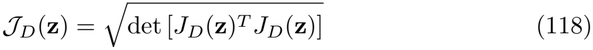

is the local volume-expansion factor of the inverse mapping. Therefore, the density with respect to the intrinsic source-space volume element can be recovered as

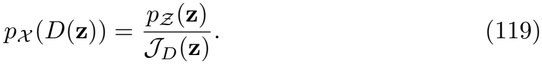

In practice, both the probability density and, in some cases, the local geometric factor must be estimated from finite data. We therefore write the corresponding estimator as

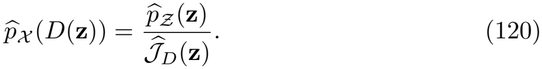

The hat notation will be used to distinguish estimated quantities from their ideal theoretical counterparts.

If direct Boltzmann inversion of the target-coordinate density defines the apparent energy

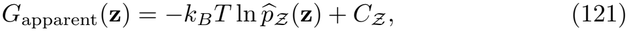

then Boltzmann inversion of the geometrically corrected density gives

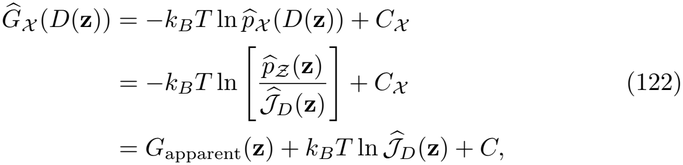

where *C* collects constants independent of the state.

Thus, the geometric correction removes the contribution associated with the choice of representation. If the forward mapping locally compresses a region, its inverse locally expands it, so that *J*_*D*_ is large. The target density is then artificially increased and the apparent energy artificially lowered. The positive correction *k*_*B*_*T* ln *J*_*D*_ raises this artificial minimum. Conversely, expansion by the forward map corresponds to *J*_*D*_ *<* 1 and the correction lowers an artificial energy barrier.

#### 4.1.1 Equivalent correction from the forward mapping

An explicit inverse is not required if the forward mapping itself is known. Using the forward volume factor introduced previously,

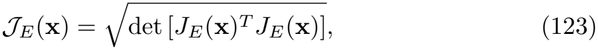

the locally regular density transformation can be written as

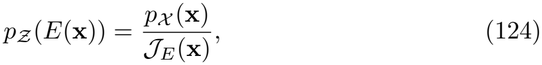

assuming locally orthonormal source coordinates. Hence,

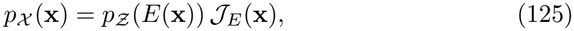

and the corresponding energy correction is

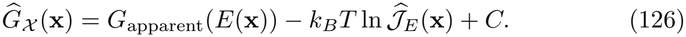

Eqs. 122 and 126 describe the same correction from opposite directions. When *E* and *D* are true local inverses, their intrinsic local volume factors are reciprocal.

#### 4.1.2 Application to the two cryo-EM mappings

The meaning of the corrected density depends on which transformation is being considered. For the image-to-latent mapping,

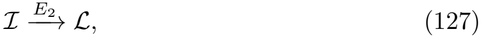

the correction removes the geometric distortion introduced by the latent-space embedding. If a decoder *D*_2_ is available,

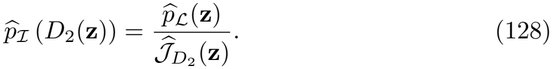

This recovers an estimate of the density present in image space. It does *not*, by itself, recover the physical conformational distribution, because the image-space distribution has already been affected by the first mapping.

For the structure-to-image transformation, and for fixed *R* and *η*,

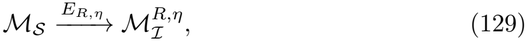

the corresponding local geometric correction can be expressed directly from the known forward mapping. In a region where *E*_*R,η*_ is locally one-to-one and has full rank *d*,

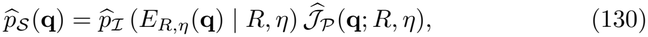

with

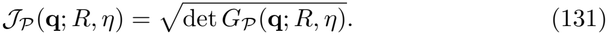

Thus, the geometric distortion introduced by projection can, in principle, be corrected locally when the orientation and imaging parameters are fixed and the restricted projection map is regular and injective.

#### 4.1.3 Limits of recovery for the first mapping

The previous equation should not be interpreted as implying that the structure-to-image transformation can generally be inverted or “compensated” from experimental images. The correction removes only the local geometric volume distortion of a regular mapping. It cannot restore information that has been lost through projection.

If distinct conformational states generate the same image, their probability masses have already been merged. Likewise, if

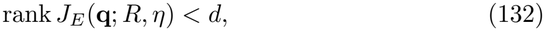

one or more conformational directions are locally unobservable. In either case, no multiplicative Jacobian correction can recover the individual populations of the unresolved structural states.

Experimental cryo-EM introduces the additional complication that *R* and *η* are normally nuisance variables rather than fixed known quantities. The image distribution is therefore the pushforward of the joint distribution

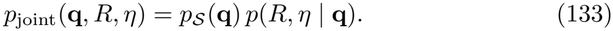

Even if the geometry of the corresponding joint mapping could be corrected, the resulting distribution would be the joint distribution over conformation, orientation, and imaging parameters. Recovering the thermodynamic conformational distribution would still require marginalization over the nuisance variables,

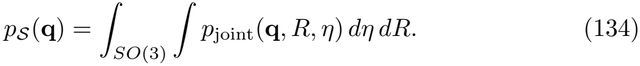

Preferred orientations and other non-uniform experimental sampling therefore cannot in general be absorbed into the projection Jacobian: *p*(*R, η* | **q**) is a statistical sampling factor, whereas *J*_*P*_ is a geometric volume factor. These contributions must be treated separately.

#### 4.1.4 Correction through the complete transformation chain

In the idealized case in which both transformations

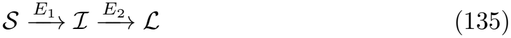

are locally regular and one-to-one, the geometric correction can be applied through the complete chain. If **i** = *E*_1_(**q**) and **z** = *E*_2_(**i**), the local volume factor of the composite mapping is

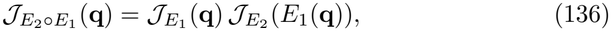

with the factors defined relative to consistent intrinsic volume elements. Consequently,

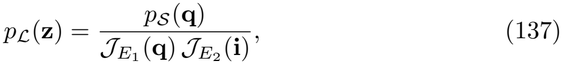

and

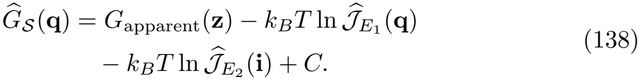

This expression shows that geometric corrections are additive at the energy level. However, Eq. 138 applies only to the regular information-preserving case. In realistic cryo-EM, the first mapping may be non-injective, rank-deficient, affected by unknown orientations, and subject to non-uniform angular sampling. In such cases, correction of the latent-space geometry is still meaningful, but it recovers at most the distribution represented in image space. Recovery of the physical thermodynamic landscape additionally requires resolving, modelling, or marginalizing the information loss and nuisance-variable effects introduced during image formation.

### 4.2 An information-theoretic correction based on a reference measure

An alternative way of removing the coordinate dependence of probability density is to compare the observed distribution with a reference distribution that is subjected to exactly the same transformation. This approach is closely related to the use of relative entropy in information theory and statistical mechanics (Jaynes, 1963).

A probability density is defined relative to a volume element and therefore changes under a transformation of coordinates. By contrast, the ratio between two densities transformed by the same locally invertible mapping is invariant to the corresponding geometric volume deformation.

Let *µ*_*X*_ denote the probability measure of the data on the source manifold and let *ν*_*X*_ be a reference probability measure on the same manifold. We write their densities with respect to the intrinsic source-space volume element as

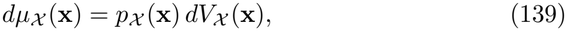

and

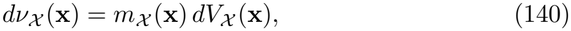

where *m*_*X*_ denotes the chosen reference density.

Both measures are transported through the same forward mapping,

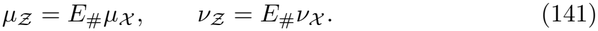

Consider first a regular region in which *E* is locally one-to-one and preserves the intrinsic dimension. Using the local inverse *D*, the two target-coordinate densities satisfy

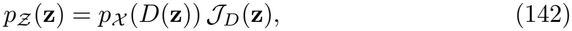

and

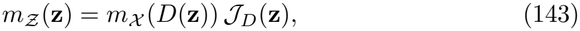

where

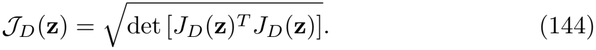

Taking the ratio of Eqs. 142 and 143 eliminates the geometric factor,

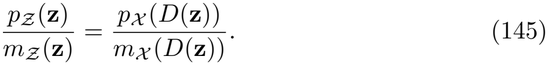

Thus, although the individual densities depend on the representation, their ratio does not. In measure-theoretic terms, this ratio is the Radon–Nikodym derivative of the data measure with respect to the reference measure, and Eq. 145 expresses its invariance under a common invertible transformation.

This property is closely related to the coordinate invariance of relative entropy. In the regular one-to-one case,

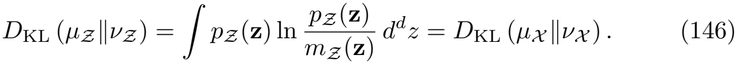

Eq. 145 can also be used to reconstruct the source-space density,

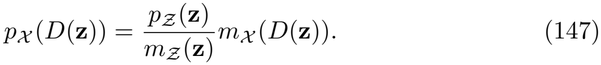

The corresponding source-space energy is therefore

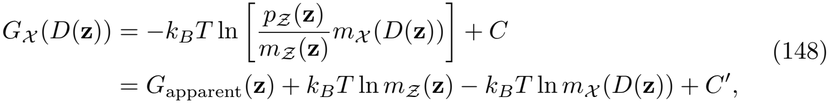

where 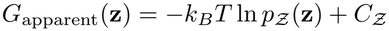.

A particularly simple choice is a reference distribution that is uniform with respect to the intrinsic volume measure of the source manifold over the region of interest,

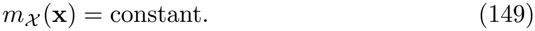

Under this choice,

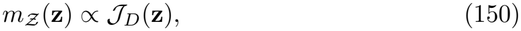

and Eq. 148 reduces, up to an additive constant, to

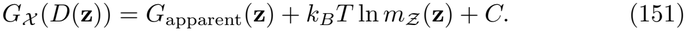

Thus, the transformed density of a uniform reference population directly encodes the geometric distortion produced by the mapping. Regions compressed by the forward map receive an increased reference density, whereas regions expanded by the forward map receive a reduced reference density. Comparing the experimental density with this reference density therefore removes the same geometric factor as the explicit Jacobian correction, without requiring the Jacobian to be calculated directly.

In practice, this suggests a computational alternative to explicit metric estimation. Samples can be generated from a chosen reference distribution *m*_*X*_, propagated through the same mapping *E*, and used to estimate 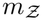. If 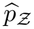 and 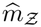 denote density estimates obtained from the experimental and reference samples, respectively, then

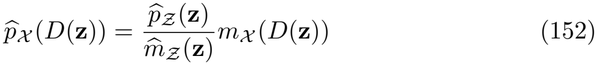

provides an empirical implementation of the same geometric correction.

#### 4.2.1 Application to the two cryo-EM mappings

For the image-to-latent transformation, the reference distribution can be defined on the image manifold and propagated through exactly the same embedding as the experimental images. The ratio *p*_*L*_*/m*_*L*_ then removes the geometric distortion introduced by the embedding and recovers the corresponding relative density in image space.

For the structure-to-image transformation, the same principle can be applied locally in regions where the projection map is regular and one-to-one. Furthermore, nuisance variables may be included in the reference construction. For example, if the experimental joint distribution is

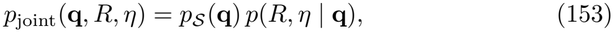

one may define a reference joint distribution

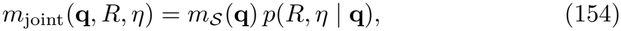

using the same conditional sampling of orientations and imaging parameters. Before projection, their ratio is then

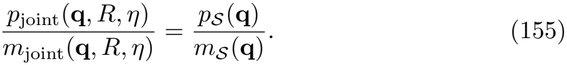

Thus, in a locally invertible region, pushing both populations through the same image-formation process cancels not only the geometric volume factor but also any orientation or imaging-condition sampling factor deliberately shared by the data and the reference population.

This construction does not, however, overcome information loss. If the structure-to-image mapping is many-to-one or rank-deficient, distinct source states are merged in image space and the pointwise identity in Eq. 145 no longer permits recovery of their individual probabilities. The reference-measure approach therefore removes geometric and, when appropriately constructed, sampling distortions, but it cannot reconstruct information that has been destroyed by the mapping.

## 5 Metric Evaluation of Structural Trajectories

The geometric considerations developed above affect not only probability densities, but also distances and trajectories. A Euclidean distance measured directly in a transformed representation generally does not coincide with the distance between the corresponding states in the source representation. Consequently, the interpretation of a trajectory must take into account the metric induced by the mapping.

An important distinction is that the recovered distance is always a distance in the source space of the particular mapping being considered. For the image-to-latent transformation, the induced metric measures distances in image space. It represents a physical structural distance only if the source space itself is structural, or if the complete mapping back to structural space can be inverted.

### 5.1 Length of a trajectory under a regular mapping

Consider the generic locally invertible mapping introduced in Section 1,

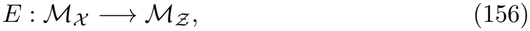

with local inverse

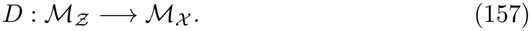

Let

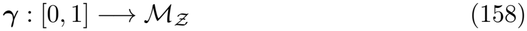

be a smooth trajectory connecting two target states,

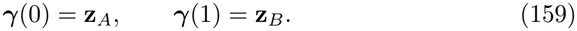

The corresponding trajectory on the source manifold is

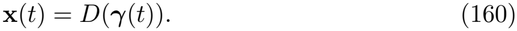

Assuming the Euclidean metric in the ambient source space, differentiation of Eq. 160 gives

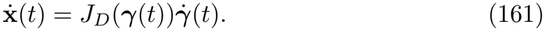

The infinitesimal source-space length is therefore determined by the pullback metric

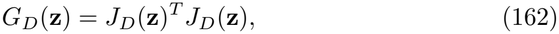

and the length of the trajectory is

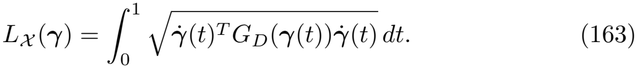

Thus, the Euclidean distance

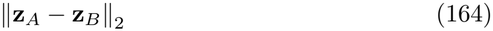

in the transformed coordinates does not, in general, measure the distance between the corresponding source states. It is equivalent to the induced distance only in the special case in which the relevant metric is Euclidean and spatially constant.

More generally, if the source manifold possesses an intrinsic metric *g*_*X*_ (**x**), the induced metric on the target coordinates is

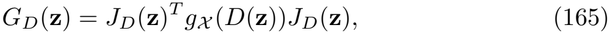

of which Eq. 162 is the Euclidean special case.

### 5.2 Geodesic distance

The shortest path between two states under the induced metric is the geodesic. The corresponding geodesic distance is

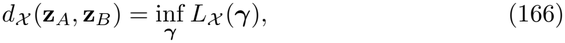

where the infimum is taken over all smooth trajectories satisfying the specified endpoints.

Let **z** = (*z*_1_, …, *z*_*d*_) denote local coordinates on _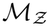_. A geodesic parameterized affinely satisfies

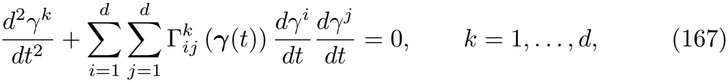

where the Christoffel symbols associated with *G*_*D*_ are

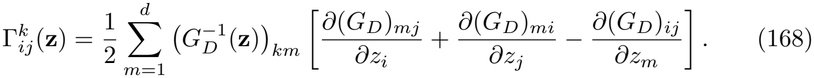

Because 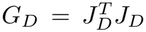, evaluation of the derivatives appearing in Eq. 168 involves second derivatives of *D*. For a complex learned decoder, explicitly constructing these derivatives and solving the resulting boundary-value problem may therefore be computationally expensive and numerically inconvenient.

### 5.3 Variational evaluation of geodesics

An alternative is to determine the path variationally. Instead of minimizing the arc length directly, one may minimize the energy functional

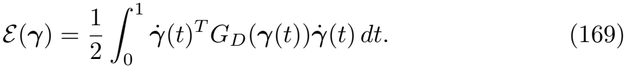

For fixed endpoints, minimizers of Eq. 169 are constant-speed geodesics and trace the same minimum-length curves as Eq. 166.

For numerical evaluation, the trajectory may be represented by a sequence of waypoints

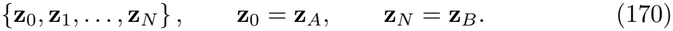

For uniformly spaced parameter values with Δ*t* = 1*/N*, a discrete approximation of the energy is

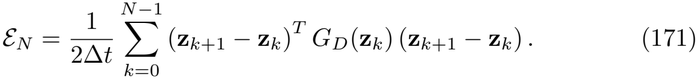

The factor 1*/*Δ*t* is constant for a fixed discretization and may be omitted when only the minimizing path is required. The internal waypoints can then be optimized while keeping the endpoints fixed.

Automatic differentiation can be used to evaluate the gradient of Eq. 171 without explicitly constructing the Christoffel symbols or the complete Hessian of the decoder. Notice that evaluating the metric

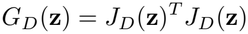

requires only first derivatives of *D*. However, optimization of the path requires differentiating the path energy with respect to the latent coordinates. Since *G*_*D*_ varies with **z**, this involves derivatives of the metric,

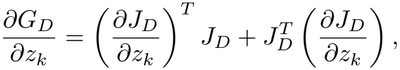

and *∂J*_*D*_*/∂z*_*k*_ contains second derivatives of *D*. Automatic differentiation therefore avoids explicitly constructing the decoder Hessian, but does not eliminate the second-order derivative information required mathematically.

Reparameterization or regularization of the waypoint spacing may be useful to prevent the discretized trajectory from becoming poorly sampled. Techniques inspired by string methods (Pan et al., 2008) or elastic-band approaches (Jónsson et al., 1998) can be adapted for this purpose, although these methods were originally developed for minimum-energy pathways rather than for Riemannian geodesics.

### 5.4 Interpretation for the two cryo-EM mappings

The meaning of the metric depends critically on which of the two transformations is being considered. For the structure-to-image mapping,

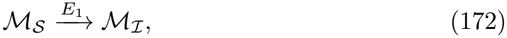

the forward metric derived previously,

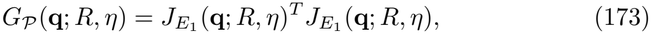

measures how a structural trajectory is perceived in image space. For a trajectory **q**(*t*) on the conformational manifold, its image-space length is

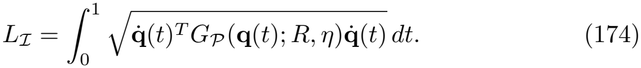

This quantity measures the image-space observability of the structural trajectory; it is not, by itself, the intrinsic physical length of that trajectory on *M*_*S*_. The latter requires a structural metric *g*_*S*_,

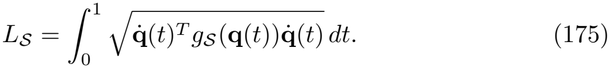

For the image-to-latent mapping,

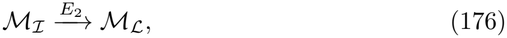

an available decoder *D*_2_ induces the metric

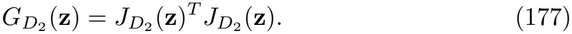

A trajectory evaluated with this metric therefore measures displacement along the reconstructed image manifold. It should not automatically be interpreted as a three-dimensional structural displacement.

A structural metric could be transferred all the way to latent coordinates only if a locally well-defined inverse of the complete transformation chain were available. Formally, if

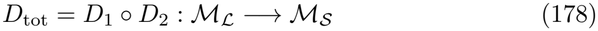

existed locally, the latent coordinates could be equipped with the structural pullback metric

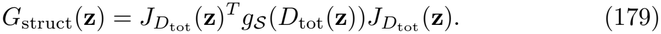

The resulting geodesic length would then have a direct interpretation as distance on the structural manifold.

In general cryo-EM data, however, the first mapping is not globally invertible: projection may merge distinct structures, eliminate conformational directions, and depend on unknown orientations and other nuisance variables. Therefore, a latent-space trajectory cannot in general be converted uniquely into a physical structural trajectory by metric correction alone. The metric induced by the latent decoder remains useful for quantifying changes in the reconstructed image manifold, but a genuinely structural distance requires additional information sufficient to resolve the structure-to-image ambiguity.

## 6 Mathematical Derivations for the 1D Analytical Model

This section particularizes the general geometric framework to the space distortion example introduced in the main text. Because the forward mapping is smooth, one-to-one, and exactly invertible, all geometric effects and their corrections can be evaluated analytically.

### 6.1 Transformation of density and apparent energy

Let the source-space probability density be the Gaussian mixture

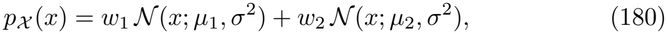

with *w*_1_ + *w*_2_ = 1, and consider the nonlinear forward mapping

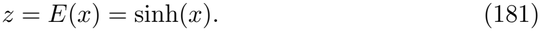

The mapping is globally invertible, with inverse

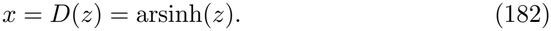

The Jacobian of the inverse mapping is

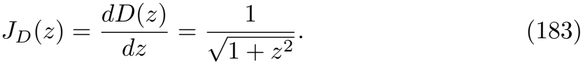

In one dimension, the local volume-expansion factor of the inverse mapping is simply the absolute value of this derivative,

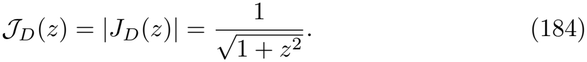

The change-of-variables formula therefore gives the density in the transformed coordinate as

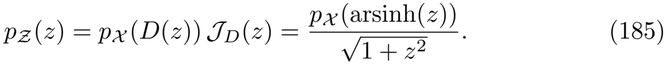

Applying Boltzmann inversion directly to *p*_*z*_(*z*) gives the apparent energy

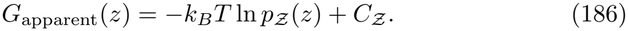

Substituting Eq. 185,

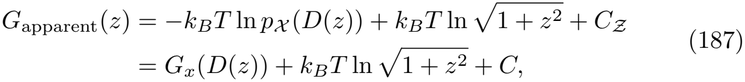

where

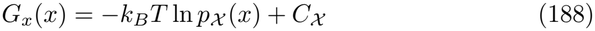

is the source-space energy landscape. Thus, the discrepancy between the source and apparent energy landscapes is entirely accounted for by the geometric term

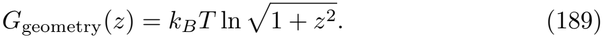

### 6.2 Geometric correction

For this one-dimensional example, the pullback metric induced by the inverse mapping is

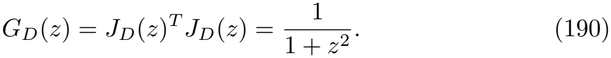

Its Riemannian volume factor is therefore

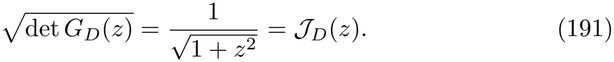

Applying the general density correction derived in Section 4 gives

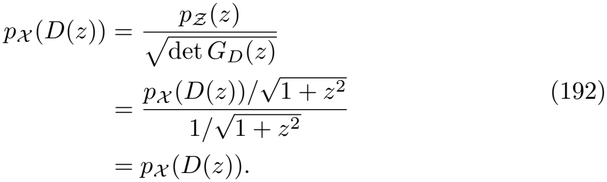

Thus, in this regular and exactly invertible example, the geometric correction recovers the source-space density exactly.

At the energy level, the equivalent correction is

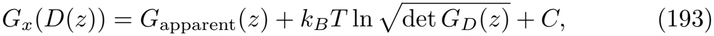

which, using Eq. 191, exactly cancels the geometric term in Eq. 187.

### 6.3 Reference-density correction

The same result can be obtained without explicitly using the metric tensor. Let *m*_*X*_ (*x*) = *c* be a reference density that is uniform with respect to *dx* over a finite source-space domain containing the region of interest. Pushing this reference distribution through the same nonlinear mapping gives

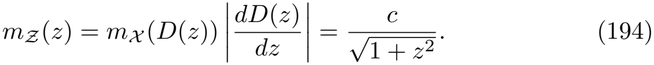

The ratio between the transformed data density and the transformed reference density is therefore

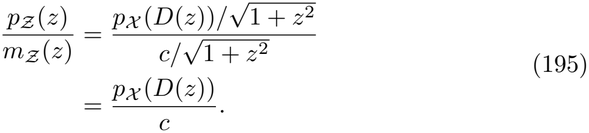

The geometric distortion cancels exactly because both distributions undergo the same transformation. Multiplying by the source reference density therefore recovers

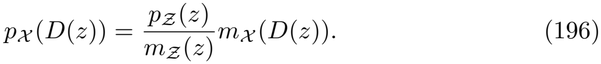

Since *m*_*X*_ = *c* is constant, its contribution to the corresponding Boltzmann inversion can be absorbed into the arbitrary additive energy constant. Consequently,

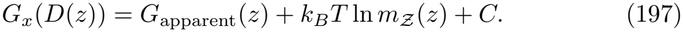

This gives exactly the same correction as Eq. 193, since 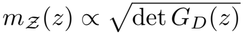.

### 6.4 Recovery of source-space distance

The same metric also recovers distances measured in the original source coordinate. Consider the two states

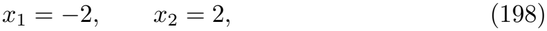

which are represented in the transformed coordinate by

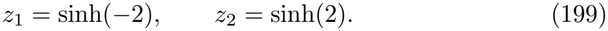

Because the manifold is one-dimensional, the path connecting the two states is unique up to parameterization. Its source-space length can therefore be obtained directly by integrating the induced line element,

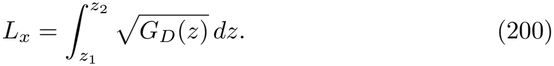

Substituting Eq. 190,

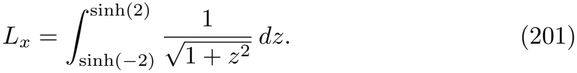

Since

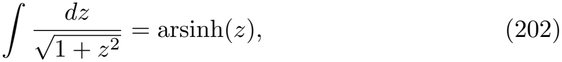

we obtain

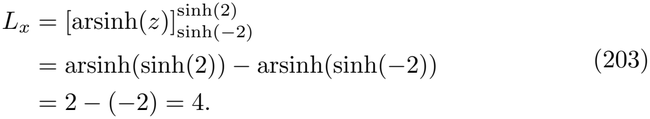

Thus, although the nonlinear transformation strongly changes Euclidean distances in the *z* coordinate, integration using the induced metric exactly recovers the original source-space distance,

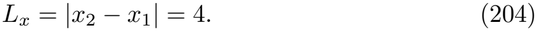

## 7 Probabilistic and geometric free energies

The geometric considerations developed in this work are closely related to a distinction that has long been recognized in the statistical-mechanics literature on collective variables. In particular, Hartmann et al. (2011) discuss two different quantities that may both be called the free energy associated with a collective variable. The distinction is useful here because it makes explicit that a free-energy landscape depends not only on probability mass, but also on the measure relative to which that probability is expressed.

Consider a molecular configuration **x** ∈ ℝ^*n*^ with potential energy *V* (**x**) and canonical configurational measure

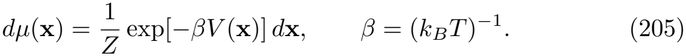

Let

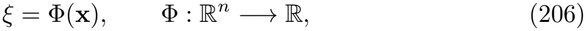

be a scalar collective variable. For a regular value *ξ*, the microscopic configurations assigned that value form the level set

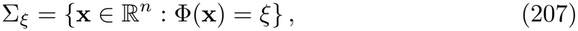

which is locally an (*n* − 1)-dimensional manifold. A scalar collective variable is therefore generally a many-to-one description: a single value *ξ* represents an entire set of microscopic configurations rather than a unique configuration.

The Jacobian of the collective-variable map is

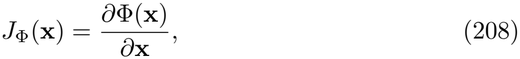

which is a 1 × *n* row vector. With the convention that ∇Φ is a column vector,

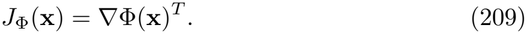

The corresponding one-dimensional Jacobian factor is

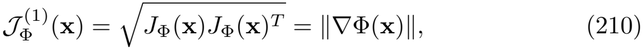

which is equivalently the single non-zero singular value of *J*_Φ_ at a regular point.

The usual probabilistic free energy is defined from the marginal probability density of the collective variable,

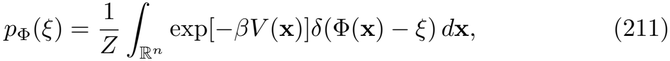

through

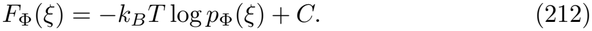

This quantity has a direct statistical interpretation: *p*_Φ_(*ξ*)*dξ* is the probability of observing the collective variable in an interval of width *dξ* around *ξ*. It is therefore a probability density defined with respect to the particular coordinate measure *dξ*.

The general coarea formula introduced in Sec. A.7 makes the geometric content of this density explicit. Applying Eq. (277) to the scalar map Φ gives

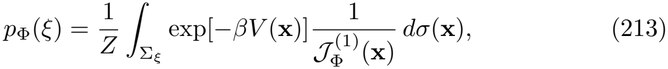

where *dσ* denotes the intrinsic (*n* − 1)-dimensional volume element on the level set Σ_*ξ*_.

Equation (213) separates two ingredients of the marginal density. The Boltzmann factor determines the statistical weight of the microscopic configurations belonging to the level set, whereas ^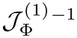^ is a geometric factor determined by how the collective variable parameterizes neighboring level sets. Geometrically, 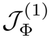 measures how rapidly the numerical value of Φ changes in the direction transverse to Σ_*ξ*_. If Φ changes rapidly between neighboring level sets, a fixed interval *dξ* corresponds to a thinner region of configuration space; if it changes more slowly, the same interval corresponds to a thicker region. The Jacobian factor accounts precisely for this difference.

This explains why the probabilistic free energy is not invariant under a reparameterization of the collective variable. Consider a smooth monotonic change of coordinate

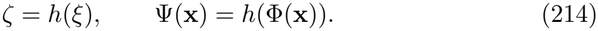

The microscopic partition of configuration space is unchanged,

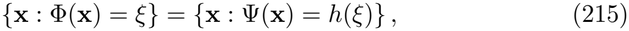

so Φ and Ψ describe exactly the same family of level sets. Nevertheless, their densities are expressed with respect to different coordinate measures. Conservation of probability gives

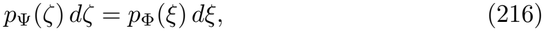

and therefore

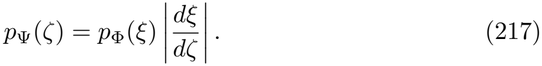

Substituting this relation into Eq. (212) yields

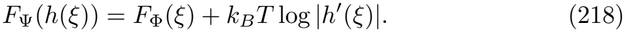

Thus, exactly the same microscopic configurations and the same probability measure can give rise to different probabilistic free-energy profiles solely because the coordinate used to label the level sets has changed. Hartmann et al. (2011) emphasize that even the locations and character of extrema of the resulting profile need not be invariant under such a reparameterization. This motivates their alternative geometric definition of free energy.

### 7.1 Geometric free energy

An alternative is to associate a free energy directly with the level set *V*_*ξ*_, rather than with the probability contained in a coordinate interval of width *dξ*. The distinction is not between Lebesgue and Riemannian integration. In both formulations, the level set is measured using its intrinsic surface element *dv*. The difference lies instead in what quantity is being measured.

In the probabilistic formulation, *p*_Φ_(*ξ*)*dξ* is the probability contained in the thin region of configuration space satisfying

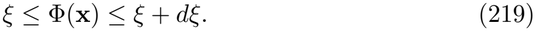

The coordinate thickness *dξ* does not, in general, correspond to a constant physical thickness in configuration space. Locally, a displacement *dl* normal to the level set produces

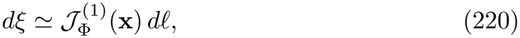

and therefore

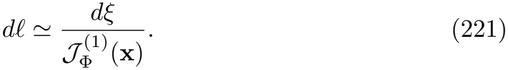

Consequently, the infinitesimal volume of the layer between neighboring level sets is

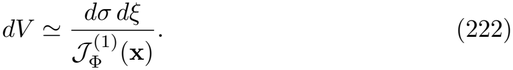

This is the geometric origin of the coarea factor appearing in Eq. (213).

The geometric formulation considered by Hartmann et al. (2011) asks a different question. Instead of measuring probability per unit coordinate interval *dξ*, it first associates a Boltzmann weight directly with the level set itself,

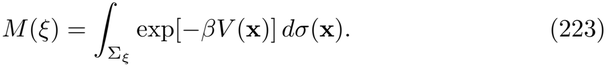

The absence of the factor 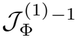 is not an omission. It reflects the fact that *M* (*ξ*) measures the Boltzmann weight of the intrinsic surface Σ_*ξ*_, rather than the probability associated with a coordinate interval surrounding it.

For comparison with an ordinary probability density, it is useful to make the normalization explicit. To do so, one must specify a reference measure on the space of level sets. Let *dν*_geo_ denote such a measure. We define

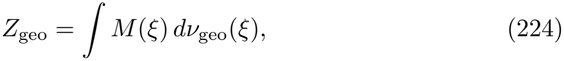

and the normalized geometric weight

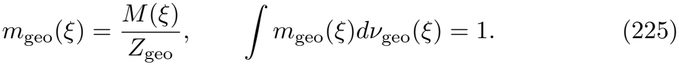

The corresponding geometric free energy may then be written as

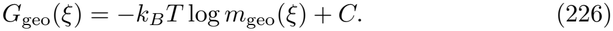

The reference measure *dν*_geo_ should not be confused with the coordinate measure *dξ*. The latter depends on the numerical parameterization chosen for the collective variable. By contrast, *dν*_geo_ is intended to represent a measure on the family of level sets itself. In general there is no unique canonical choice of such a measure; specifying it is part of specifying what is meant by the normalized geometric distribution. This is another manifestation of the general principle emphasized throughout this work: normalization of a density is meaningful only after its reference measure has been specified.

If Ψ = *h* ∘ Φ is merely a smooth reparameterization, the corresponding level sets are identical. Provided that *dν*_geo_ denotes the same intrinsic measure on this family of level sets, merely expressed using different labels, one has

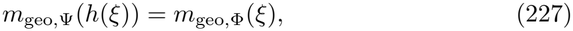

and consequently

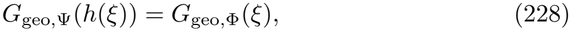

up to the arbitrary additive constant.

The probabilistic and geometric definitions therefore refer to different reference measures. The probabilistic free energy in Eq. (212) describes the marginal statistics of a specified collective variable relative to its coordinate measure *dξ*. The geometric free energy in Eq. (226) instead describes the relative Boltzmann weights of the underlying level surfaces with respect to a chosen measure *dν*_geo_ on the family of such surfaces. The difference between them is therefore not a difference in probability mass, but a difference in the measure relative to which that mass or weight is expressed. In the molecular-dynamics literature this distinction is also related to the Fixman correction and to the difference between conditional and constrained ensembles (Hartmann et al., 2011).

### 7.2 Relation to the present formulation

The distinction above is closely related to the problem considered in this work, although the settings are not identical. In our formulation, a probability measure is transported through a representation map

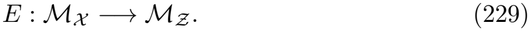

When *E* is locally regular and one-to-one on the manifold of interest, the same probability mass is represented using a different local volume element. The density in the transformed representation therefore acquires the Jacobian or Gram-volume factor derived in the main text and in the mathematical appendix. The apparent free energy

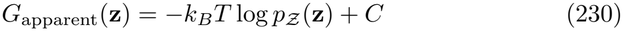

is consequently analogous to the probabilistic free energy *F*_Φ_: it is a free energy defined from a density with respect to the coordinate volume of the chosen representation.

The correction developed in this work asks instead for the density relative to a specified source-space or intrinsic reference measure. In that respect, it has the same motivation as the geometric formulation of Hartmann et al. (2011): quantities that are intended to describe the underlying physical ensemble should not depend on an arbitrary stretching or compression of the coordinates used to represent it. The two constructions are not, however, identical. Hartmann et al. consider collective variables whose level sets may contain many microscopic configurations and define a geometric free energy by integrating the Boltzmann weight over those level sets. Our local Jacobian correction primarily concerns regular transformations between manifolds of the same intrinsic dimension, for which no information is lost and the deformation can be described by a local metric or volume factor.

This difference is important for cryo-EM. A latent representation may act as a reparameterization of an underlying low-dimensional manifold in some regions, in which case the geometric correction discussed here can remove the coordinate-volume distortion. In other regions, however, the complete structure–image–latent mapping may be non-injective: distinct molecular states can generate indistinguishable observations or may be deliberately grouped into the same latent state. In such cases, a free energy associated with the latent variable is necessarily a coarse-grained quantity over the set of source states compatible with that value. A geometric definition can specify how such a set is measured, but it cannot recover distinctions that the mapping has removed.

The two viewpoints therefore lead to the same general lesson. Expressions of the form

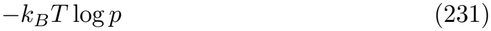

have no coordinate-independent interpretation until the measure with respect to which *p* is a density has been specified. The probabilistic formulation describes probability per unit coordinate volume; the geometric formulation describes probability relative to an intrinsic measure of the underlying states. The Jacobian and Riemannian-volume corrections considered in this work make this distinction explicit for the sequence of representations encountered in cryo-EM.

## A Appendix: Fundamental Mathematical Concepts

This appendix summarizes the main concepts from differential geometry and probability theory used throughout this work. The purpose is to provide an intuitive mathematical background for the transformation of distances, volumes, and probability densities between different representations of the same underlying system.

### A.1 Manifolds, ambient spaces, and local coordinates

A *d*-dimensional manifold is a space that, in a sufficiently small neighborhood of each point, can be described using *d* continuous coordinates. Formally, every point possesses a neighborhood that can be mapped smoothly onto an open subset of ℝ^*d*^. These local parameterizations are called charts.

A manifold may be embedded in an ambient space of much higher dimension. For example, a two-dimensional surface may be embedded in ℝ^3^, while a low-dimensional manifold of cryo-EM images may be embedded in an ambient space whose dimension equals the number of image pixels.

In the notation used throughout this work, we write

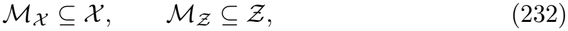

for the source and target manifolds. In the regular, information-preserving case,

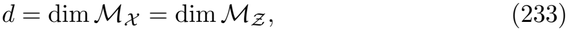

even though the corresponding ambient spaces may have different dimensions.

If

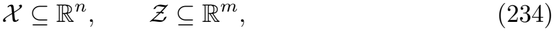

then generally

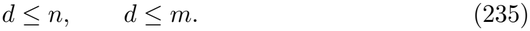

Reducing the ambient dimensionality therefore does not necessarily imply loss of information. Information is locally lost only if the rank of the mapping restricted to the intrinsic manifold becomes smaller than *d*.

### A.2 Smooth mappings and local invertibility

Let

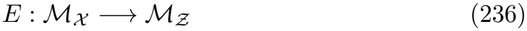

denote a smooth transformation between two manifolds.

If *E* is smooth, one-to-one, onto its image, and possesses a smooth inverse, it defines a diffeomorphism between the corresponding manifolds. A diffeomorphism preserves the local topology of the manifold, but it need not preserve distances, angles, areas, or volumes. Intuitively, it may stretch or compress different regions without tearing the manifold or merging distinct points. If, in addition, *E* preserves the Riemannian metric, and hence distances between points, it is an isometry; when it is also a diffeomorphism, it is an isometric diffeomorphism.

When a local inverse exists, we denote it by

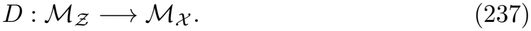

The existence of a local inverse requires that the mapping preserve the intrinsic dimension and have full rank in the region considered. A global inverse additionally requires that distinct source states are not mapped onto the same target state.

### A.3 The Jacobian and local geometric distortion

A smooth nonlinear transformation can be approximated locally by a linear map. This first-order approximation is described by its Jacobian. Let

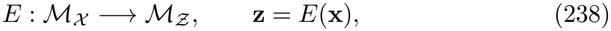

where **x** = (*x*_1_, …, *x*_*d*_) are local coordinates on the *d*-dimensional source manifold *M*_*X*_. If the target representation is embedded in an *m*-dimensional ambient space, the Jacobian of the forward mapping is

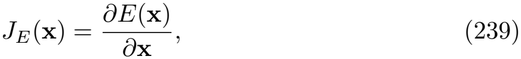

which is generally an *m* × *d* matrix. In particular, the Jacobian need not be square even when the mapping preserves all *d* intrinsic degrees of freedom.

An infinitesimal displacement *d***x** on the source manifold produces, to first order,

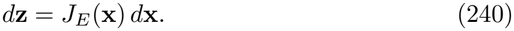

Assuming a Euclidean metric in the target representation, the squared length of this displacement after the mapping is

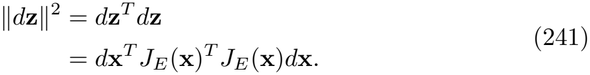

This motivates the definition

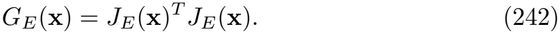

The matrix *G*_*E*_ is the Gram matrix associated with the forward mapping. Equivalently, it is the Euclidean metric of the target representation pulled back to the source coordinates. This terminology is worth emphasizing: *G*_*E*_ acts on source-space tangent vectors *d***x**, but the length that it assigns to them is the length of the corresponding displacement *d***z** measured in the target representation,

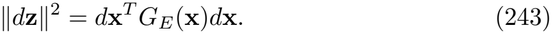

Thus, *G*_*E*_ describes how strongly different infinitesimal directions of the source manifold are expressed in the target representation.

This interpretation can also be seen directly from the columns of the Jacobian. Let

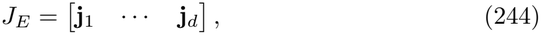

where **j**_*i*_ = *∂E/∂x*_*i*_ is the target-space displacement generated by varying the source coordinate *x*_*i*_. Then

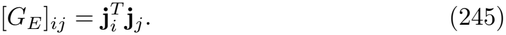

The diagonal elements therefore measure the squared magnitude of the target-space change produced by each source-coordinate direction, whereas the off-diagonal elements measure the angles and local coupling between the corresponding directions after the mapping.

The same information can be expressed through the singular-value decomposition

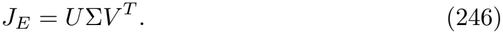

It follows that

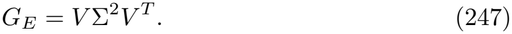

If the source coordinates are locally orthonormal with respect to the chosen source metric, the columns of *V* identify locally orthogonal source directions, while the singular values *σ*_*j*_ give the corresponding linear stretching factors. Equivalently, if

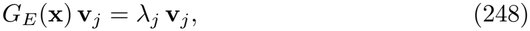

then

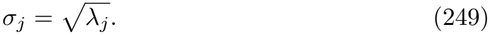

Values *σ*_*j*_ *>* 1 indicate local expansion in the corresponding direction, whereas 0 < *σ*_*j*_ *<* 1 indicate local compression. If *σ*_*j*_ = 0, a non-zero displacement of the source manifold produces no first-order change in the target representation. The mapping is then locally rank-deficient in that direction and the corresponding information is not observable through the mapping.

In the locally orthonormal case, *G*_*E*_ = *I* means that all infinitesimal lengths and angles are preserved, so that the mapping is locally isometric. More generally, departures of *G*_*E*_ from the identity quantify the anisotropic geometric deformation introduced by the representation.

The directional changes of length also determine the change of local volume. For a full-rank mapping of a *d*-dimensional manifold, the local volume expansion factor is

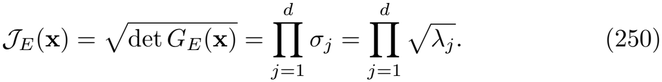

Thus, *G*_*E*_ contains more information than the scalar volume factor: it describes the directional stretching and compression of the mapping, whereas *J*_*E*_ summarizes their combined effect on an infinitesimal *d*-dimensional volume. This is the same volume factor that appears in the change-of-variables relation for probability densities.

If the source coordinates are not locally orthonormal, let *g*_*X*_ (**x**) denote their intrinsic metric. In that case *G*_*E*_ still describes the metric induced by measuring displacements in the target representation, but the volume deformation must be measured relative to the intrinsic source volume. The corresponding expansion factor is

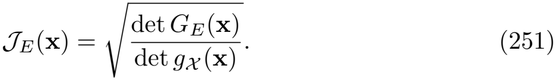

Likewise, local isometry corresponds to *G*_*E*_(**x**) = *g*_*X*_ (**x**) rather than necessarily *G*_*E*_ = *I*.

It is useful to contrast this forward construction with that obtained from an inverse or reconstruction map. Suppose that, locally,

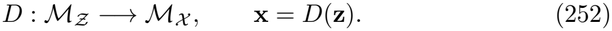

Then

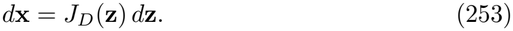

If distances in the source representation are Euclidean, the corresponding metric in the target coordinates is

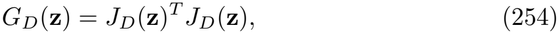

so that

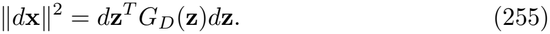

Thus, whereas *G*_*E*_ acts on source-coordinate displacements and measures how they appear in the target representation, *G*_*D*_ acts on target-coordinate displacements and measures their corresponding length in the reconstructed source representation. If the source manifold carries a non-Euclidean metric *g*_*X*_, the latter generalizes to

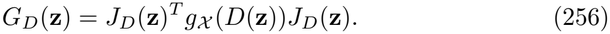

### A.4 Riemannian volume element

The metric introduced in the previous section determines not only infinitesimal lengths and angles, but also the intrinsic volume element of the manifold.

Consider a local inverse or reconstruction map

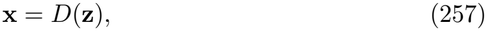

where **z** = (*z*_1_, …, *z*_*d*_) parameterizes a *d*-dimensional manifold. If distances in the source representation are Euclidean, the induced metric in the **z** coordinates is

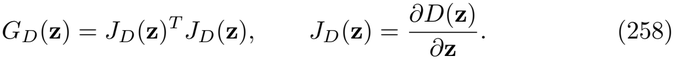

As discussed above, this metric satisfies

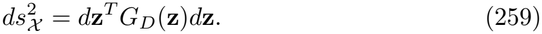

The same metric determines how an infinitesimal coordinate volume *d*^*d*^*z* = *dz*_1_ … *dz*_*d*_ corresponds to intrinsic volume on the source manifold. If *J*_*D*_ has full column rank, the source-space volume element expressed in the coordinates **z** is

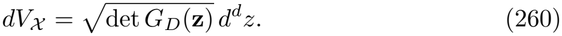

We therefore define

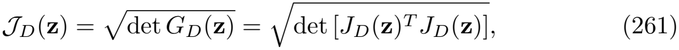

which measures the local *d*-dimensional volume expansion produced by the map *D*.

Geometrically, if the singular values of *J*_*D*_ are *σ*_1_, …, *σ*_*d*_, then

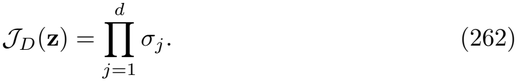

Thus, 𝒥_*D*_ *>* 1 indicates that an infinitesimal coordinate volume in **z** expands when mapped to the source manifold, whereas 𝒥_*D*_ *<* 1 indicates contraction. If any singular value vanishes, 𝒥_*D*_ = 0 and the mapping is locally rank-deficient.

When *J*_*D*_ is square, the Gram determinant reduces to the familiar Jacobian determinant,

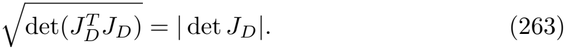

The absolute Jacobian determinant used in elementary change-of-variables calculus is therefore a special case of the Gram-volume factor appropriate when a *d*-dimensional manifold is embedded in a higher-dimensional space.

More generally, if the source manifold carries a metric *g*_*X*_ (**x**) rather than the Euclidean metric, the induced metric is

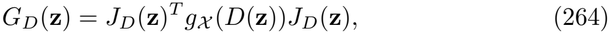

and Eq. 260 remains valid with this more general definition of *G*_*D*_.

### A.5 Probability measures and probability densities

A probability measure assigns probability mass to regions of a space. Let *µ*_*X*_ denote the probability measure on *M*_*X*_. If it possesses a probability density *p*_*X*_ (**x**) with respect to the intrinsic volume element, then

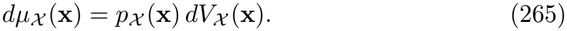

The forward mapping transports the measure to the target manifold through the pushforward

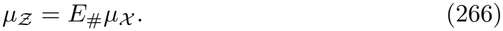

For any measurable region *B* ⊆ *M*_Z_,

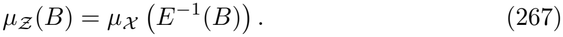

Thus, the probability mass itself is transported consistently by the mapping. The numerical value of a probability density, however, depends on the local volume element used to represent that probability mass.

### A.6 Transformation of probability densities

Consider a regular region in which *E* preserves the intrinsic dimension and is locally one-to-one. Using the local inverse *D*, conservation of probability gives

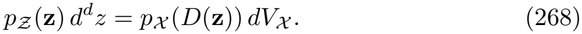

Using Eq. 260,

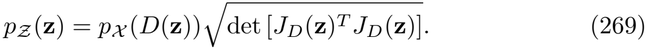

Equivalently, if locally orthonormal source coordinates are used, the forward formulation gives

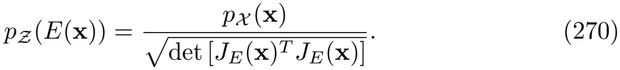

These expressions show why probability density is representation-dependent. If the forward mapping locally compresses a region, the same probability mass occupies a smaller target-space volume and its density increases. Conversely, local expansion decreases the target-space density.

The probability measure has not changed; only the volume relative to which its density is expressed has changed.

### A.7 The coarea formula and dimension-reducing mappings

The change-of-variables formulas derived above assume that the mapping is locally one-to-one and preserves the intrinsic dimension of the manifold. A more general situation occurs when a smooth mapping sends a *d*-dimensional source manifold onto a manifold of lower dimension *d*^′^ ≤ *d*. In that case, many source states may correspond to the same target state, and the probability assigned to a target point must be obtained by integrating over its entire preimage.

Let

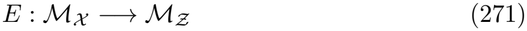

be a smooth mapping whose differential has constant rank *d*^′^ in the region under consideration,

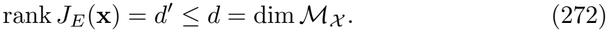

For a regular target point **z**, the corresponding preimage, or *fiber*,

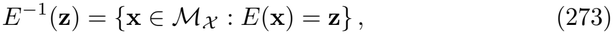

is locally a (*d* − *d*^′^)-dimensional manifold. Thus, when *d*^′^ *< d*, a single target state represents a continuum of source states rather than a unique point.

The appropriate extension of the ordinary change-of-variables theorem is the *coarea formula*. Let

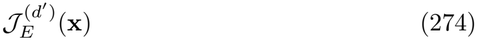

denote the *d*^′^-dimensional Jacobian of *E*, defined as the product of the *d*^′^ non-zero singular values of *J*_*E*_(**x**),

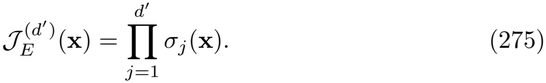

Equivalently, it measures the local volume deformation in the directions that remain observable after the mapping.

For a sufficiently regular function *f*, the coarea formula can be written schematically as

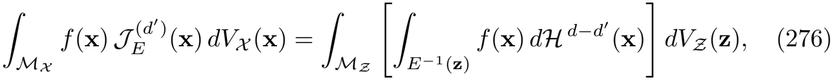

where 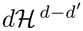 denotes the intrinsic (*d* − *d*^′^)-dimensional measure along the fiber. Equivalently,

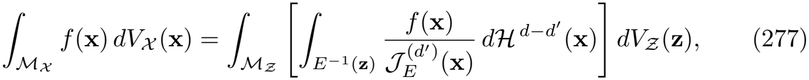

where the second form applies on regular regions where ^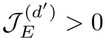^.

The geometric meaning of Eq. (277) is that an integral over the complete source manifold can be decomposed into two parts: integration along each fiber *E*^−1^(**z**) and integration over the target states **z**. The factor 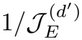 compensates for the local rate at which the mapping changes volume in the *d*^′^ directions transverse to the fibers.

This formula directly determines the pushforward probability density in the many-to-one case. If

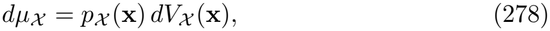

then the density of the pushforward measure with respect to *dV*_Z_ is

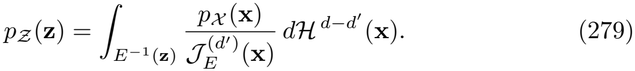

Thus, probability contributions from all source states mapped to the same target state are added together.

The locally invertible change-of-variables formula derived previously is recovered as the special case *d*^′^ = *d*. The fibers are then zero-dimensional and, if the mapping is locally one-to-one, each fiber contains a single source point. Equation (279) therefore reduces to Eq. (270). If the mapping is globally many-to-one but still has full rank, the fiber consists locally of isolated points and the target density is obtained by summing the contribution from each branch.

At the opposite extreme, when *d*^′^ *< d*, the fibers have positive dimension. The mapping has eliminated *d* − *d*^′^ local degrees of freedom, and the observed density is obtained by integrating over all source states that have become indistinguishable. The coarea formula correctly describes the resulting pushforward probability, but it does not invert this loss of information: once the contributions have been combined along a fiber, their individual probabilities cannot be recovered from the target density alone.

### A.8 Geometric distortion and information loss

The preceding formulas apply to the regular, locally one-to-one case. Geometric distortion and information loss should be distinguished.

If

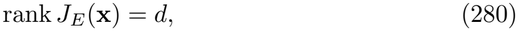

the mapping preserves all infinitesimal directions of the source manifold. Distances and volumes may still be distorted, but this distortion can, in principle, be accounted for using the induced metric or the corresponding Jacobian volume factor.

If instead

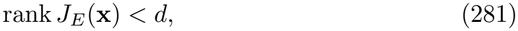

at least one tangent direction is locally eliminated. Likewise, if

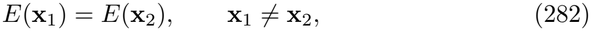

distinct source states become indistinguishable in the target representation.

These cases represent genuine information loss rather than merely a geometric change of coordinates. The pushforward probability measure remains well defined, but the locally invertible change-of-variables formula no longer applies. As shown by the coarea formula in Sec. A.7, the target density is obtained by integrating the probability contributions from all source states belonging to the same fiber. This determines the observable distribution correctly, but no local metric or Jacobian correction can recover degrees of freedom that have been eliminated by the transformation.

### A.9 Relevance to cryo-EM

The distinction between geometric distortion and information loss is central to the two transformations considered in this work,

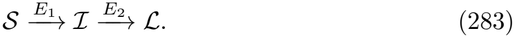

The first mapping, from molecular structure to image space, is determined by the physical image-formation process. Projection can distort distances and volumes on the conformational manifold, but it can also be non-injective or rank-deficient for particular structural variations and viewing directions.

The second mapping, from image space to a latent representation, is chosen or learned computationally. Even when it preserves all relevant information, it may introduce substantial stretching and compression of the image manifold. Consequently, distances and probability densities measured directly in latent coordinates depend on the geometry of the chosen representation.

The mathematical framework developed in this work therefore separates three different questions: whether probability mass is preserved, how local distances and volumes are distorted, and whether information has been irreversibly lost. The first is naturally described by probability measures, the second by Jacobians and Riemannian metrics, and the third by the rank and injectivity properties of the mapping.

